# Target-cached co-folding and diffusion compression for accelerated large-scale virtual screening

**DOI:** 10.64898/2026.12.03.770953

**Authors:** Kaiming Wen, Shuming Bi, Yanruo Li, Hao Xu, Qi Wen, Yue Yang, Dacheng Ma

**Author notes:** To whom correspondence should be addressed (D. Ma). These authors contributed equally: Kaiming Wen, Shuming Bi, Yanruo Li. Work performed by Kaiming Wen, Shuming Bi, and Yanruo Li during internships at the School of Biotechnology, Jiangnan University.

## Abstract

All-atom co-folding models accurately predict protein–ligand structures; in particular, Boltz-2 combines structural modeling with quantitative binding affinity prediction, showing strong potential for structure-based drug discovery. However, recomputing deep Pairformer layers and multi-step diffusion for each candidate prevents screening large chemical libraries. In virtual screening, early Pairformer computation is largely redundant because receptor inputs remain constant across millions of ligands. Here, we present a training-free target-caching framework, TaiFoldHT, which reuses cached receptor representations in early layers while keeping terminal layers unfrozen to preserve induced-fit co-folding accuracy. Extending this design, TaiFoldHT-VS skips diffusion during affinity scoring to match uncached Boltz-2 across benchmarks at 9.8-fold speedup, while TaiFold-vinaHT handles large receptors under low memory. Deployed across 18 targets against 355 million ZINC22 compounds each, this framework bridges all-atom modeling and large-scale drug discovery.

## Introduction

Structure-based virtual screening enables early-stage drug discovery to explore multi-billion-compound make-on-demand libraries, such as ZINC22^1^, prior to chemical synthesis ^2–8^. Classical physics-based docking programs such as AutoDock Vina ^9,10^ and Glide ^11^ achieve high throughput by treating receptors as largely rigid, yet struggle to capture induced-fit pocket flexibility and binding affinity. Deep learning docking models, including GNINA ^12^, DiffDock ^13^, EquiBind ^14^, DynamicBind ^15^, and SurfDock ^16^, accelerate pose generation but often show limited physical validity and generalization to unfamiliar pockets ^17,18^. Contrastive learning methods such as DrugCLIP ^19,20^ and ConPLex ^21^ search massive chemical libraries rapidly, yet achieve lower ranking accuracy than all-atom structural modeling.

Building on advances in protein structure prediction ^22^, all-atom co-folding models such as RoseTTAFold All-Atom ^23^, Umol ^24^, AlphaFold 3^25^, Boltz-1^26^, Chai-1^27^, Protenix ^28,29^, and OpenFold3 ^30^ predict protein–ligand complexes with substantially higher structural accuracy. Notably, Boltz-2^31^ couples all-atom structure prediction with quantitative binding affinity estimation. However, deploying all-atom co-folding to screen large chemical libraries against a fixed target remains computationally prohibitive. Deep Pairformer layers couple receptor and ligand representations through triangular updates whose cost scales cubically with complex token count, which is dominated by the receptor. Recent acceleration attempts illustrate an unresolved trade-off between throughput and all-atom accuracy. Hybrid docking and co-folding approaches such as Boltzina ^32^ bypass coordinate diffusion by feeding rigid docking poses into cropped pocket Pairformer layers, yet still recompute pocket representations per ligand without full receptor context. Alternatively, reducing Pairformer recycling to a single pass yields only modest speedups while degrading pocket geometry and repeating redundant early receptor updates.

In virtual screening against a given target, receptor sequence, multiple sequence alignment (MSA), and cofactor context remain constant across candidate ligands, motivating the precomputation and reuse of receptor Pairformer representations. However, reusing receptor representations without retraining is challenging because triangular operations couple receptor and ligand states: freezing all layers blocks induced-fit pocket adaptation, whereas caching joint states precludes reuse across ligands. Resolving this tension requires identifying the depth through which receptor representations remain effectively ligand-invariant, preserving terminal bidirectional layers for induced-fit remodeling, and compressing downstream diffusion and affinity scoring within GPU memory.

Here, we present a training-free target-caching framework comprising **TaiFoldHT**, its high-throughput screening configuration **TaiFoldHT-VS**, and a low-memory mode, **TaiFold-vinaHT**, for large receptors (Fig. 1). By reusing cached receptor representations in early Pairformer layers while keeping terminal layers unfrozen, TaiFoldHT preserves induced-fit co-folding accuracy and transfers directly without retraining to Protenix ^28,29^ and OpenFold3 ^30^. Extending this design, TaiFoldHT-VS skips diffusion during affinity scoring to match uncached Boltz-2 across structural ^18,33^, virtual screening, and binding affinity benchmarks ^34–36^ at nearly tenfold speedup, while TaiFold-vinaHT scores large receptors exceeding GPU memory. Demonstrated in a three-stage ZINC22^1^ campaign across 18 targets, this framework makes all-atom co-folding practical for large-scale virtual screening.

**Fig. 1.**
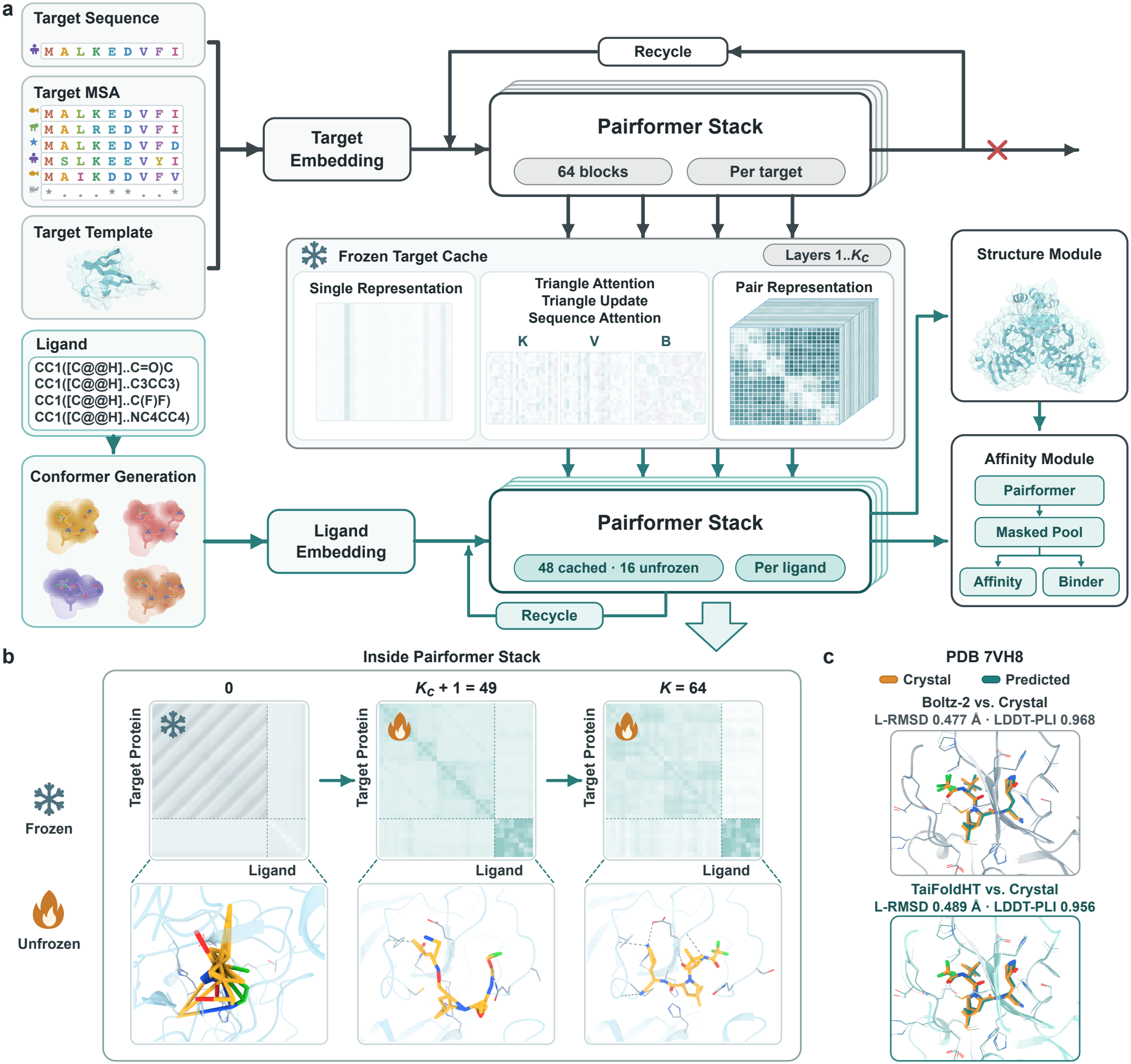
Architecture and structural accuracy of target Pairformer caching in TaiFoldHT. **a**, Overview of TaiFoldHT separating one-time target precomputation from per-ligand co-folding. Protein–ligand and intra-ligand pair blocks update against cached receptor Pairformer representations across layers 1 … *K*_*c*_ before 16 unfrozen terminal layers, coordinate diffusion, and affinity scoring. **b**, Partitioning of the *K* = 64 Pairformer stack at layers 0, *K*_*c*_ + 1 = 49, and *K* = 64, showing *K*_*c*_ = 48 frozen layers and 16 unfrozen terminal layers. **c**, Predicted vs. co-crystal nirmatrelvir poses in the SARS-CoV-2 main protease homodimer (PDB 7VH8, rendered in UCSF ChimeraX ^40^, template-assisted; template-free metrics in Supplementary Table 7) for Boltz-2 (L-RMSD 0.477 Å, LDDT-PLI 0.968) and TaiFoldHT (0.489 Å, 0.956).

## Results

### Target caching in early Pairformer layers preserves induced-fit accuracy

To accelerate all-atom co-folding across candidate ligands without retraining, we developed TaiFoldHT on top of the 64-layer Pairformer stack of Boltz-2^31^ (Fig. 1a). By default, TaiFoldHT caches precomputed receptor representations across the first *K*_*c*_ = 48 layers while leaving the terminal 16 layers unfrozen (Fig. 1b). Across these cached layers, receptor pair representations remain fixed while only protein–ligand and intra-ligand pair blocks attend to and update against the precomputed receptor background. Joint protein–ligand updates then resume across the final 16 layers before 20-step coordinate diffusion and affinity scoring. We first tested this partition on the SARS-CoV-2 main protease (Mpro) homodimer bound to nirmatrelvir (Protein Data Bank [PDB] ^37^ 7VH8^38^; Fig. 1c). TaiFoldHT recovered the co-crystal pose at 0.489 Å ligand root-mean-square deviation (L-RMSD) and 0.956 protein–ligand interface local distance difference test (LDDT-PLI) ^39^, closely matching uncached Boltz-2 (0.477 Å and 0.968; Supplementary Table 7).

To determine where in the Pairformer stack receptor representations remain effectively ligand-invariant, we varied the cache depth *K*_*c*_ from 32 to 60 on FoldBench ^33^ (*n* = 200 complexes; Fig. 2a). TaiFoldHT maintained consistent pose accuracy (L-RMSD < 2 Å) and joint interface success (L-RMSD < 2 Å and LDDT-PLI > 0.8) from *K*_*c*_ = 32 through *K*_*c*_ = 48, before accuracy declined when fewer than 16 terminal layers remained unfrozen. At *K*_*c*_ = 48, TaiFoldHT achieved 70.5% best-of-five pose success and 61.0% joint success, compared with 76.0% and 70.5% for uncached 200-step Boltz-2 (Supplementary Table 1). Across all 200 complexes, TaiFoldHT reached a median L-RMSD of 1.07 Å and a median LDDT-PLI of 0.857. Furthermore, convergence profiling confirmed that cached receptor representations stabilize after three target-only recycling passes and that per-ligand accuracy peaks at three cycles (Supplementary Table 1). These results indicate that leaving the final 16 layers unfrozen is sufficient to preserve co-folding accuracy across diverse targets.

**Fig. 2.**
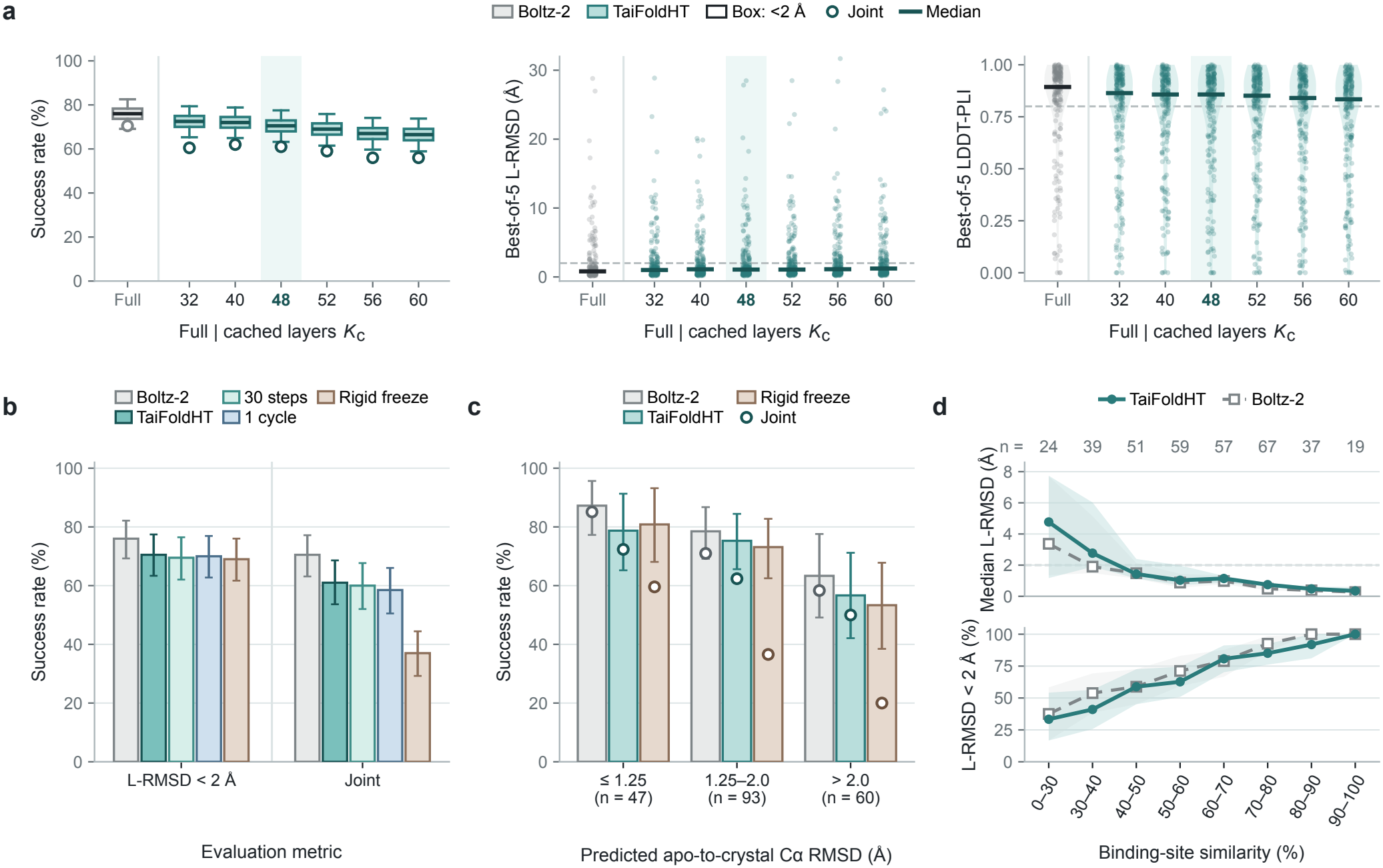
Cache depth optimization, receptor flexibility ablations, and Runs N’ Poses generalization. **a**, FoldBench accuracy across cache depths *K*_*c*_ = 32–60 (retaining fixed cofactors) versus uncached Boltz-2 (*n* = 200 complexes, 142 clusters; Supplementary Table 1). Panels show best-of-five L-RMSD < 2 Å (boxes), joint success (L-RMSD < 2 Å and LDDT-PLI > 0.8, circles), and per-complex L-RMSD and LDDT-PLI distributions with medians (horizontal bars; dashed lines, 2 Å and 0.8 thresholds; shaded band, *K*_*c*_ = 48). **b**, Controlled ablations on FoldBench comparing Boltz-2, default TaiFoldHT (20 steps, 3 cycles), 30 steps, 1 cycle, and rigid apo freezing. **c**, FoldBench complexes stratified by predicted apo-to-crystal pocket C*α* RMSD (≤1.25, 1.25–2.0, and > 2.0 Å; bars, L-RMSD < 2 Å; circles, joint success). **d**, Runs N’ Poses accuracy across *n* = 353 complexes in eight binding-site similarity bins (0%–30% pooled; Supplementary Table 3), showing median L-RMSD (top) and L-RMSD < 2 Å success rate (bottom). Error bars and bands show 95% bootstrap CIs (2,000 cluster replicates in **a**–**c**).

To dissect which architectural choices sustain interface accuracy, we performed controlled ablations on FoldBench (Fig. 2b and Supplementary Table 1). Extending coordinate diffusion from 20 to 30 steps did not improve pose or interface accuracy, whereas reducing candidate recycling to one cycle lowered joint success modestly to 58.5%. To test whether caching early Pairformer representations outperforms simply fixing receptor coordinates, we rigidly froze predicted unbound (apo) receptor atoms during diffusion while denoising only the ligand. Although rigid receptor freezing retained 69.0% pose placement below 2 Å, it reduced joint success by 24.0 percentage points to 37.0% (McNemar *P* = 6.12 × 10^−13^) and increased severe steric clashes over fourteenfold. Stratifying complexes by apo-to-crystal pocket deformation clarified the mechanism underlying this drop (Fig. 2c). Whereas TaiFoldHT tracked uncached Boltz-2 across rigid, moderate, and flexible pockets, rigid receptor freezing fell to 20.0% joint success when pocket backbone remodeling exceeded 2.0 Å. The same failure mode recurred in Protenix and OpenFold3 (Supplementary Fig. 3). Caching early receptor representations while preserving terminal bidirectional coupling and flexible diffusion therefore captures induced-fit binding interfaces far more accurately than freezing precomputed apo receptor coordinates.

Prospective virtual screening targets unfamiliar chemotypes, making generalization across binding-site similarity essential. Across all 353 Runs N’ Poses ^18^ complexes, TaiFoldHT achieved 70.0% pose success and 67.7% joint success at a 4.7-fold speedup, closely tracking uncached Boltz-2 (75.1% and 73.4%; Fig. 2d and Supplementary Table 3). TaiFoldHT tracked uncached Boltz-2 across all similarity bins, rising from low-similarity systems to 100% pose and joint success (median L-RMSD 0.34 Å) in the highest similarity bin. Comparable accuracy held across multi-chain complexes and multi-ligand assemblies (Supplementary Fig. 1 and Supplementary Table 3), demonstrating that 16 unfrozen terminal layers generalize across both low- and high-similarity binding interfaces.

Finally, we tested an optional cross-cycle update that injects receptor recycling shifts directly at layer 49 without runtime overhead (Methods). On FoldBench, propagating this update raised best-of-five pose success from 70.5% to 72.0% without regressing solved complexes, and reached 63.5% joint success when paired with tighter initial diffusion noise (Supplementary Table 2).

### All-atom cached screening matches uncached Boltz-2 across established benchmarks

Although Pairformer caching accelerates structure prediction, standard Boltz-2 executes a second 200-step diffusion rollout inside its affinity module, creating another bottleneck in virtual screening. To remove this bottleneck while remaining blind to the binding pocket, we developed TaiFoldHT-VS, which combines single-cycle cached co-folding and 20-step structure diffusion with affinity scoring that skips coordinate diffusion (Aff-0; Methods). Instead of regenerating coordinates during affinity evaluation, Aff-0 routes the predicted complex structure directly into the unmodified affinity module and scoring heads. Controlled ablations on CASP16 confirmed that direct coordinate reuse preserves affinity calibration, whereas truncating the affinity diffusion rollout degrades scoring accuracy (Supplementary Fig. 4 and Supplementary Table 6).

We next evaluated whether combining target caching with Aff-0 scoring preserves active–decoy enrichment across diverse protein families. Across all 79 targets of DEKOIS 2.0^34^, TaiFoldHT-VS closely tracked uncached Boltz-2 in receiver operating characteristic area under the curve (mean ROC AUC 0.901 vs. 0.911; Fig. 3a). Moreover, TaiFoldHT-VS achieved a nearly sixfold higher top-1% enrichment factor (EF 1%, 24.01 vs. 4.06) than AutoDock Vina (mean ROC AUC 0.610; Supplementary Table 4). In low-memory mode, docking-guided TaiFold-vinaHT also outperformed AutoDock Vina across 73 of 79 targets, reaching a mean ROC AUC of 0.897. Retaining all-atom co-folding in TaiFoldHT-VS nevertheless yielded consistently higher precision–recall AUC (PR AUC, *P* = 1.06×10^−5^) and Boltzmann-enhanced discrimination of ROC (BEDROC) ^41^ (*P* = 5.32 × 10^−4^; Supplementary Table 4).

Because curated decoy sets have higher active fractions than experimental screens, we evaluated library-wide ranking under severe class imbalance across seven MF-PCBA ^35^ bioassays totaling 349,716 compounds (Fig. 3b and Supplementary Table 5). TaiFoldHT-VS matched uncached Boltz-2 in macro ROC AUC (0.800) and BEDROC (*α* = 80.5), while slightly exceeding it in macro average precision (AP) and BEDROC (*α* = 20). Furthermore, TaiFoldHT-VS substantially outperformed published Boltzina ^32^ metrics and exceeded AutoDock Vina over ninefold in expected EF 1%. Across paired assay-level bootstrap replicates, 95% confidence intervals for all metric differences relative to Boltz-2 spanned zero, reflecting the seven-assay sample size (Supplementary Table 5). Per-assay ROC curves and assay filtering criteria are detailed in Methods and Supplementary Fig. 6.

**Fig. 3.**
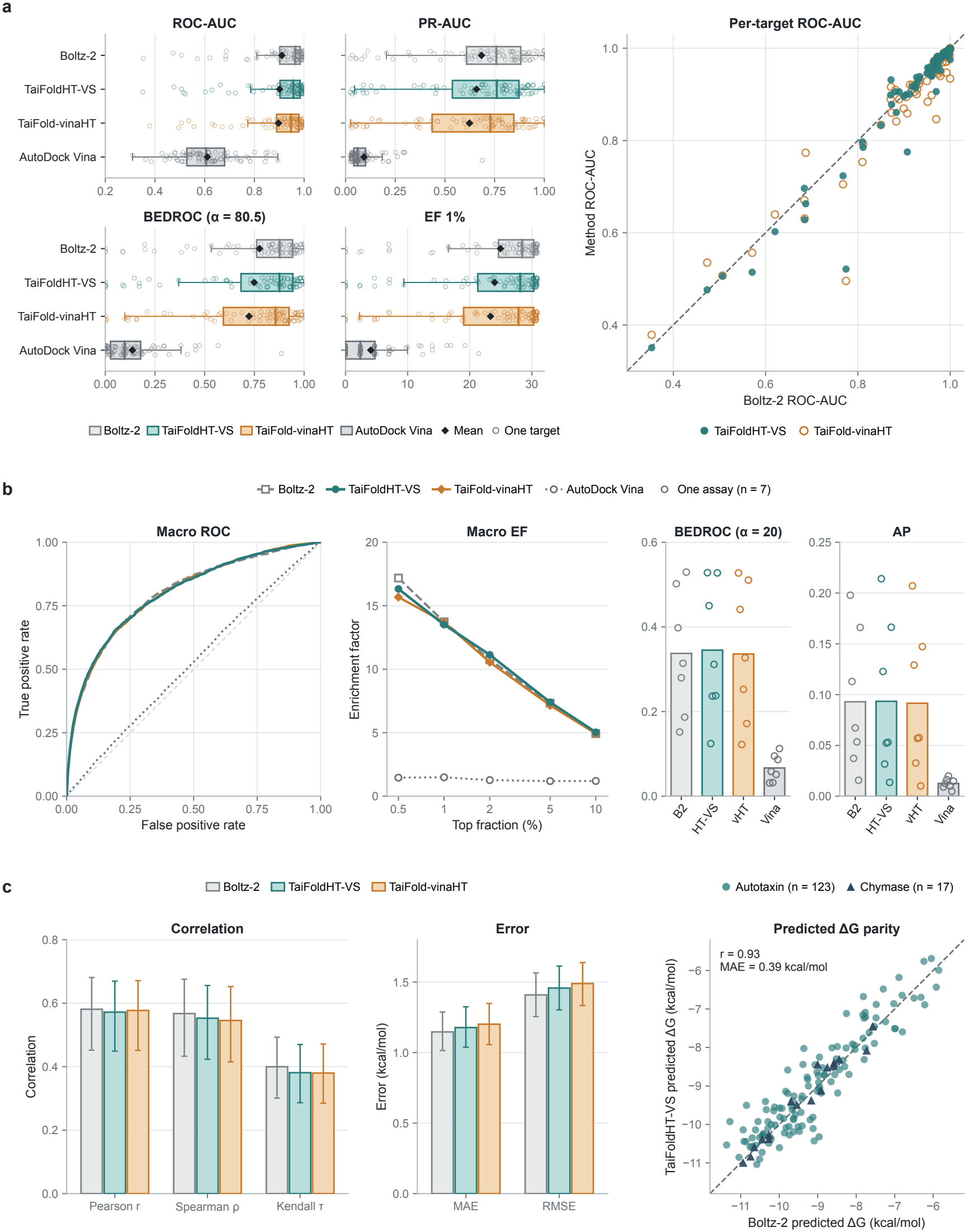
Virtual screening enrichment and binding affinity prediction across established benchmarks. **a**, DEKOIS 2.0 performance across *n* = 79 targets comparing Boltz-2, TaiFoldHT-VS, TaiFold-vinaHT, and AutoDock Vina on ROC AUC, PR AUC, BEDROC (*α* = 80.5), and EF 1%. Box plots show medians (center lines), interquartile ranges (boxes), 1.5 × interquartile whiskers, means (diamonds), and individual targets (circles), alongside per-target ROC AUC parity (right; Supplementary Table 4). **b**, Library-wide MF-PCBA screening across *n* = 7 bioassays (349,716 compounds, 4,003 actives; Supplementary Fig. 6 and Supplementary Table 5), showing macro ROC curves, expected enrichment factors (0.5%– 10%), BEDROC (*α* = 20), and macro AP (B2, Boltz-2; HT-VS, TaiFoldHT-VS; vHT, TaiFold-vinaHT; Vina, AutoDock Vina). **c**, CASP16 affinity benchmark (*n* = 140: Autotaxin, *n* = 123; Chymase, *n* = 17; Supplementary Table 6), showing sample-weighted correlations, prediction errors (kcal mol^−1^), and predicted Δ*G* parity between TaiFoldHT-VS and Boltz-2 (right; *r* = 0.93, MAE = 0.39 kcal mol^−1^). Error bars in **c** indicate 95% CIs from 10,000 paired bootstrap replicates.

Beyond binary hit classification, lead optimization requires quantitative binding energy prediction. Across 140 ligands in the CASP16^36^ affinity benchmark, TaiFoldHT-VS matched uncached Boltz-2 with a sample-weighted Pearson *r* of 0.57 and a mean absolute error (MAE) of 1.18 kcal mol^−1^ (Fig. 3c and Supplementary Table 6). Predicted Δ*G* values correlated tightly between TaiFoldHT-VS and uncached Boltz-2 (*r* = 0.93, MAE = 0.39 kcal mol^−1^; Fig. 3c), confirming that Aff-0 preserves quantitative calibration.

### Runtime decomposition explains GPU scaling and cross-architecture transfer

Skipping cubic receptor updates across cached early Pairformer layers shifts the primary runtime bottleneck to downstream diffusion, affinity scoring, and device memory capacity as receptor size grows. Across six GPU-resident targets spanning 205–734 tokens on an 80 GiB GPU, TaiFoldHT-VS achieved a 9.8-fold median end-to-end speedup (9.4–10.0-fold) over uncached Boltz-2 (Fig. 4a). Notably, one-time target precomputation amortized within 0.27–1.04 ligands (Supplementary Table 7). In contrast, docking-guided TaiFold-vinaHT yielded smaller gains on compact targets (3.7-fold at 205 tokens), where CPU docking latency dominates, before approaching TaiFoldHT-VS (9.1-fold at 734 tokens) as Pairformer cost grew cubically.

**Fig. 4.**
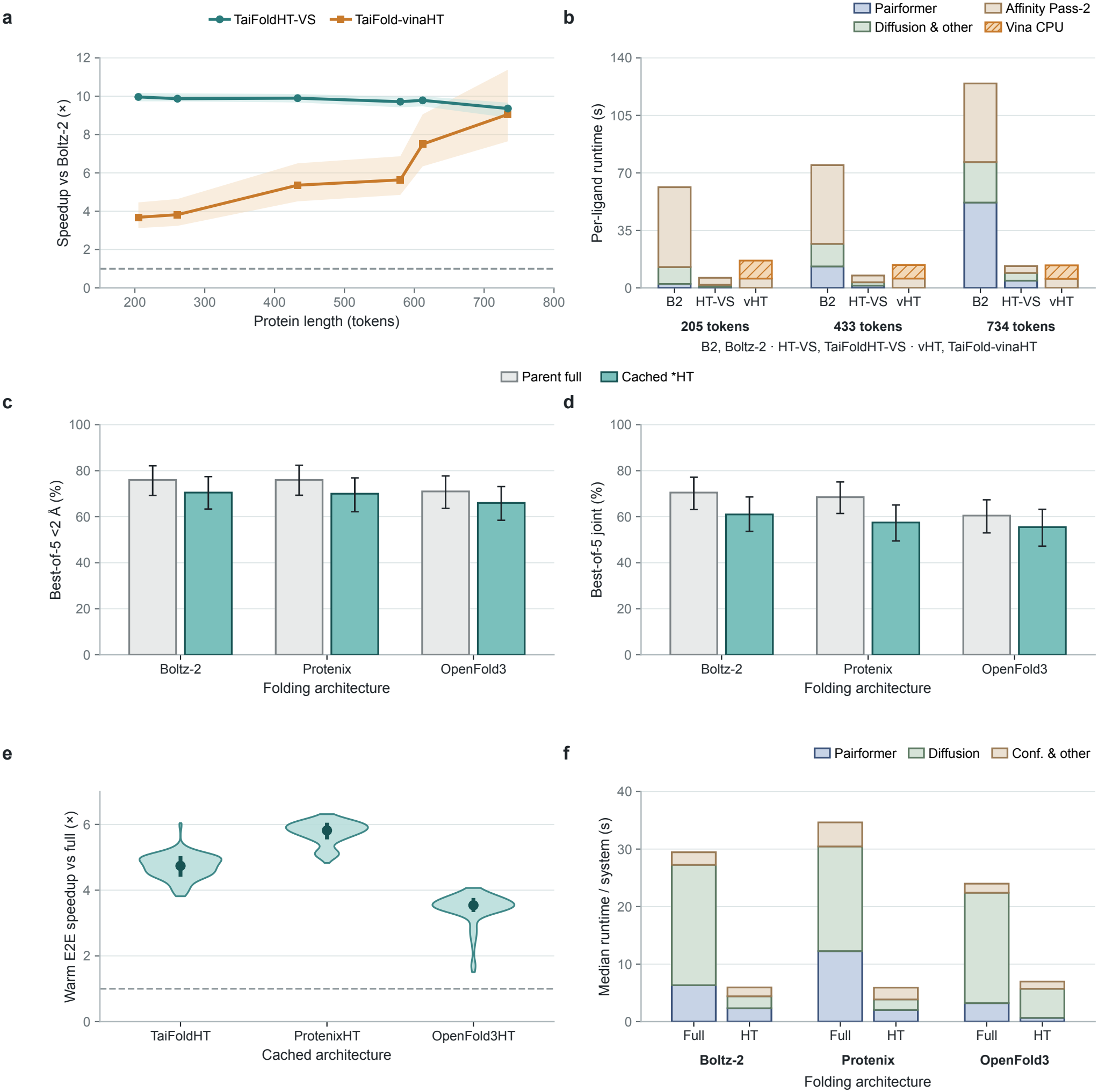
Throughput scaling, runtime decomposition, and cross-architecture transfer. **a**, End-to-end speedups relative to uncached Boltz-2 across six GPU-resident targets (205–734 tokens; three replicates per target) for TaiFoldHT-VS and TaiFold-vinaHT. Lines and shaded bands show medians and 95% bootstrap CIs (dashed line, 1×; targets > 800 tokens in Supplementary Fig. 2 and Supplementary Table 7). **b**, Per-ligand runtime breakdown at 205, 433, and 734 tokens for Boltz-2 (B2), TaiFoldHT-VS (HT-VS), and TaiFold-vinaHT (vHT) across Pairformer, diffusion and other, affinity Pass-2, and Vina CPU stages. **c**,**d**, Cross-architecture transfer across Boltz-2, Protenix, and OpenFold3 on FoldBench (*n* = 200 complexes), comparing full baselines (Parent full) and cached models (Cached *HT: TaiFoldHT, ProtenixHT, OpenFold3HT) on best-of-five L-RMSD < 2 Å (**c**) and joint success (**d**; error bars, 95% cluster-bootstrap CIs; Supplementary Table 8). **e**, Violin distributions of end-to-end speedup over full baselines across *n* = 200 complexes (points, medians; thick bars, interquartile ranges). **f**, Median per-system runtime breakdown across Pairformer, diffusion, and confidence and overhead stages.

Per-stage runtime decomposition explains both scaling regimes (Fig. 4b). In uncached Boltz-2, the 200-step affinity diffusion pass dominates per-ligand latency on compact proteins, whereas the Pairformer stack becomes the primary bottleneck on larger receptors. Compressing both stages simultaneously enabled TaiFoldHT-VS to cut per-ligand latency from 61.3–124.4 s to 6.2–13.3 s. However, beyond roughly 800 tokens, quadratic receptor pair caches exceed 80 GiB of GPU memory (Supplementary Fig. 2 and Supplementary Table 7). Streaming oversized caches from host CPU memory reduced throughput below uncached Boltz-2 owing to repeated data transfers. Adaptively lowering cache depth to *K*_*c*_ = 40 restored GPU residency and a 3.0-fold structure speedup on 846-token Autotaxin. For receptors up to 1,365 tokens, low-memory TaiFold-vinaHT maintained ∼17 s per-ligand latency, achieving 10.5–23.2-fold end-to-end speedups over Boltz-2 (Supplementary Table 7).

Because target caching relies only on separating Pairformer representations from coordinate diffusion, we next tested whether this strategy generalizes across co-folding architectures. Without retraining, we applied the same caching design to Protenix ^28,29^ (ProtenixHT) and OpenFold3 ^30^ (OpenFold3HT) alongside TaiFoldHT on FoldBench (Fig. 4c,d). Leaving 16 terminal layers unfrozen in Boltz-2 and eight in Protenix and OpenFold3 preserved pose success within 5.0–6.0 percentage points of full baselines (70.5% vs. 76.0%, 70.0% vs. 76.0%, and 66.0% vs. 71.0%, respectively). Joint interface success remained within 5.0– 11.0 percentage points of full models and within 7.0 percentage points of uncached controls with matched diffusion steps, with OpenFold3HT reaching 55.5% versus 54.5% (Supplementary Table 8). Relative parity remained unchanged after excluding covalent complexes (Supplementary Table 8). Across all three models, freezing unbound receptor coordinates sharply degraded joint accuracy, confirming that keeping terminal Pairformer layers unfrozen is required across co-folding architectures rather than specific to Boltz-2 (Supplementary Fig. 3).

On FoldBench, cached inference achieved 3.5–5.8-fold median end-to-end speedups over unmodified full models across all three architectures (Fig. 4e,f and Supplementary Table 8). To separate step reduction from target caching, we also benchmarked uncached controls with matching diffusion step counts (Supplementary Table 8). ProtenixHT (*c* = 3) and OpenFold3HT (*c* = 1) used identical cycle counts to their controls, isolating 1.82-fold and 1.23-fold Pairformer speedups. Because Boltz-2’s 20-step control ran four cycles versus three in TaiFoldHT, its 1.72-fold end-to-end and 2.70-fold Pairformer gains combine a 2.02-fold per-cycle caching speedup with cycle reduction. Even on compact FoldBench targets, caching yielded net end-to-end gains on Boltz-2 and Protenix while remaining near parity (0.99-fold) on OpenFold3, where 50-step diffusion dominates runtime. Stratifying by sequence length confirmed that net caching speedups increased monotonically across all three models, reaching 1.10–1.46-fold end-to-end on receptors ≥ 400 tokens (Supplementary Table 8).

### Three-stage cached screening scales across 18 targets on ZINC22

Finally, we deployed a three-stage virtual screening pipeline across 18 co-crystal structures (17 unique proteins) against ∼355 million ZINC22 compounds per target, totaling 6.38 billion evaluations (Fig. 5a; Methods). Following DrugCLIP ^19,20^ screening, pocket-guided TaiFoldHT-VS scored 89,985 candidates with zero numerical failures, and five-sample TaiFoldHT refined the top 9,000 molecules into 900 shortlisted candidates spanning 691 unique Murcko ^42^ scaffolds (Supplementary Table 9 and Supplementary Table 12). Expanding the Stage-2 TaiFoldHT-VS screening depth monotonically increased Top-50 median binding probabilities across all 18 targets (Fig. 5b). Because larger candidate pools can inflate upper-tail scores mechanically, we tested whether deeper rescoring improves experimental hit recovery on DEKOIS 2.0. Widening the AutoDock Vina shortlist fed into TaiFold-vinaHT from 1.5% to 5.0% of each library nearly doubled top-1% active recall from 5.32% to 10.37% (Supplementary Table 10).

**Fig. 5.**
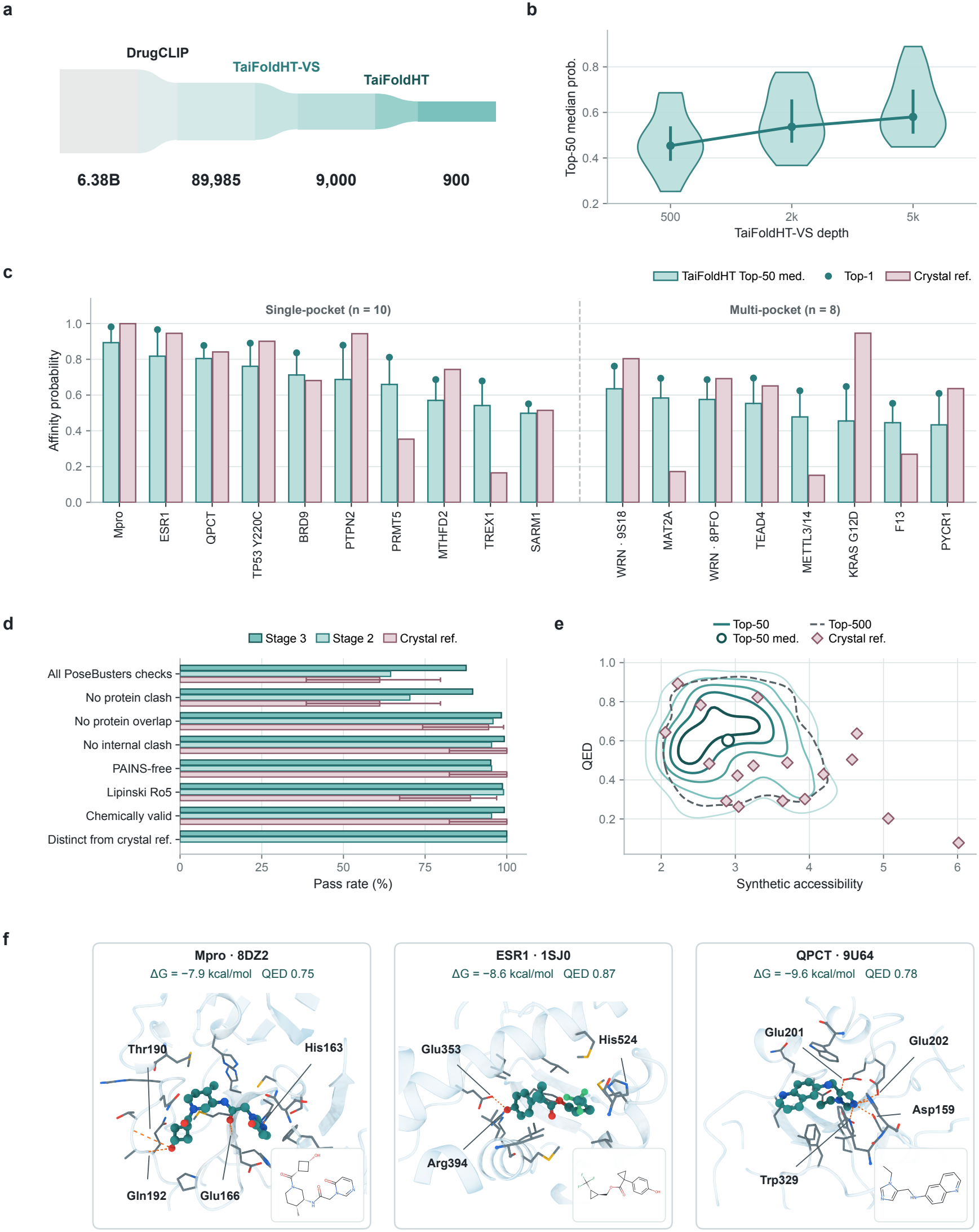
Large-scale three-stage virtual screening across 18 targets on ZINC22. **a**, Three-stage screening funnel across 18 co-crystal structures (17 unique proteins) starting from ∼355 million ZINC22 compounds per target (6.38 billion DrugCLIP evaluations). Pocket-guided TaiFoldHT-VS (89,985 scored) and five-sample TaiFoldHT (9,000 refined) yielded 900 shortlisted candidates across 691 Murcko scaffolds (Supplementary Table 12). **b**, Violin plots of Top-50 median binding probability across Stage-2 TaiFoldHT-VS depths (500, 2,000, and 5,000 compounds per target; points and bars, medians and interquartile ranges across *n* = 18 targets; Supplementary Table 10). **c**, Per-target Stage-3 Top-50 median (bars) and Top-1 (stems) affinity probabilities versus co-crystallized ligands across single-pocket (*n* = 10) and multi-pocket (*n* = 8) targets. **d**, PoseBusters and medicinal chemistry pass rates (including Lipinski rule of five [Ro5]) comparing Stage-3 Top-50 shortlisted candidates (*n* = 900, `best-valid-of-5`; `model_0` = 69.1%), Stage-2 Top-50 (*n* = 900), and co-folded crystal ligands (*n* = 18; error bars, 95% Wilson CIs; Supplementary Table 9). **e**, Chemical space (QED versus synthetic accessibility) showing Stage-3 Top-50 contours and median, Top-500 outer contour, and crystal references. **f**, Representative Stage-3 candidates passing all PoseBusters checks in complex with Mpro (8DZ2), ESR1 (1SJ0), and QPCT (9U64), showing predicted Δ*G*, QED, 2D chemical structures, and annotated pocket residues and hydrogen bonds (orange dashed lines; compound identifiers and SMILES in Supplementary Table 12).

To verify score calibration across the cascade, we compared Stage-3 shortlisted candidates against co-crystallized ligands across all 18 targets and evaluated negative and uncached controls (Fig. 5c and Supplementary Fig. 5). Shortlisted candidates surpassed co-crystallized ligands by median binding probability on six targets and by top-ranked score on ten, spanning both canonical single-pocket and multi-pocket receptors. Across KRAS G12D, TP53 Y220C, and glutaminyl-peptide cyclotransferase (QPCT), prioritized Stage-2 candidates scored 1.5–2.2-fold higher by median binding probability than lower-ranked negative controls (Mann–Whitney *P* < 10^−50^; Methods). Across 453 paired ligands on the same targets, blind uncached Boltz-2 closely reproduced cached binding probabilities (*r* = 0.79–0.93) and affinities (*r* = 0.88–0.96; Supplementary Fig. 5).

Five-sample Stage-3 refinement substantially improved physical validity and binding-site geometry over single-sample Stage-2 screening (Fig. 5d and Supplementary Table 9). Across Top-50 shortlisted candidates on all 18 targets, compliance across all 25 PoseBusters ^17^ checks rose from 64.4% in Stage 2 to 69.1% for top-confidence Stage-3 poses (`model_0`). Selecting the highest-confidence valid pose among five diffusion samples (`best-valid-of-5`) further raised compliance to 87.6%, exceeding co-folded crystal references (61.1%). Among these Stage-3 candidates, chemical validity, protein volume clearance, internal geometry, Lipinski ^43^, and pan-assay interference compounds (PAINS) ^44^ pass rates all exceeded 95%, with 89.6% free of protein clashes (Fig. 5d). Furthermore, under `best-valid-of-5`, Stage-3 refinement narrowed the PoseBusters difference between single-pocket and multi-pocket targets to statistical non-significance across Top-500 candidates (*P* = 0.35, whereas top-confidence `model_0` poses retained a difference; Supplementary Table 9), preserved pocket localization across monomers and dimers, and remained consistent across the 17 unique proteins (Supplementary Table 9). Shortlisted candidates occupied favorable drug-likeness (QED) ^45^ and synthetic accessibility (SA) ^46^ regimes while exhibiting low extended-connectivity fingerprint 4 (ECFP4) ^47^ similarity to co-crystallized ligands (Fig. 5e). Representative Stage-3 candidates passing all PoseBusters checks illustrate canonical polar recognition within distinct binding pockets (Fig. 5f and Supplementary Table 12). In SARS-CoV-2 Mpro (PDB 8DZ2; Δ*G* = −7.9 kcal mol^−1^, QED = 0.75), a top-ranked candidate forms hydrogen bonds with His163, Glu166, Thr190, and Gln192 (90.9% native contact recall). Similarly, candidates targeting estrogen receptor *α* (ESR1; PDB 1SJ0; Δ*G* = −8.6 kcal mol^−1^, QED = 0.87) and QPCT (PDB 9U64; Δ*G* = −9.6 kcal mol^−1^, QED = 0.78) form hydrogen bonds with Glu353 and Arg394 (extending toward His524) and with Asp159, Glu201, Glu202, and Trp329, respectively.

## Discussion

Target Pairformer caching transforms all-atom co-folding from a single-complex structure predictor into a scalable engine for structure-based virtual screening without retraining model weights. Across virtual screening campaigns, receptor sequences, multiple sequence alignments, structural templates, and catalytic cofactors remain invariant across millions of candidate ligands. Precomputing receptor representations in early Pairformer layers eliminates redundant cubic updates over intra-receptor pairs, where evolutionary covariation and global fold geometry stabilize once warmup recycling converges. Restoring bidirectional coupling across terminal Pairformer layers preserves ligand-induced pocket remodeling, while reusing predicted coordinates in the affinity module eliminates secondary diffusion sampling. Direct transfer across Boltz-2, Protenix, and OpenFold3 without retraining indicates that this separation between global fold consolidation and local pocket adaptation is shared across modern co-folding architectures.

Within large-scale drug discovery pipelines, cached co-folding bridges rapid library screening and atomic-resolution candidate refinement ^8^. Contrastive learning models such as DrugCLIP ^19,20^ rapidly filter multi-billion-compound libraries to thousands of candidates per target, whereas conventional docking sacrifices receptor flexibility and all-atom affinity calibration. For targets fitting within GPU memory, TaiFoldHT-VS provides blind or pocket-guided all-atom scoring fast enough to evaluate expanded candidate pools directly after initial screening, recovering active chemotypes missed by narrower docking cutoffs. Five-sample TaiFoldHT refinement subsequently resolves steric clashes and local geometric strain across canonical single-pocket targets as well as multi-pocket and dimeric receptors. Because cached co-folding closely tracks full uncached inference overall, uncached multi-cycle co-folding serves simply as an optional final confirmation step at the apex of this funnel when maximal fidelity on a small set of top-ranked candidates or large backbone rearrangements justifies full computational cost.

Several methodological boundaries define the current scope of deployment and motivate future extensions. Because cached receptor pair representations scale quadratically with sequence length, large multi-domain receptors eventually exceed 80 GiB of GPU memory. While adaptive cache depth reduction and low-memory TaiFold-vinaHT maintain throughput in this regime, quantizing cached representations ^48^ or restricting storage to binding-site neighborhoods ^24^ could further lower memory demand on commodity GPUs. Furthermore, extending our run-time benchmarks from 80 GiB MTT S5000 GPUs to NVIDIA A100 and H100 architectures will be needed to establish cross-platform scaling across hardware ecosystems. Combining target caching with lightweight fine-tuning tailored to cached inference and distilled diffusion samplers ^49^ may further improve accuracy on highly flexible pockets, alongside prospective biochemical and crystallographic validation of the shortlisted ZINC22 candidates.

## Methods

### Target Pairformer caching in TaiFoldHT

An all-atom co-folding model processes *F* = *P* + *P*_fixed_ invariant target tokens, comprising *P* receptor protein tokens and *P*_fixed_ fixed structural metal ions or biological cofactors (*F* = *P* for protein-only targets). These target tokens are paired with *L*_lig_ candidate ligand tokens (*F ≫ L*_lig_, total *N* = *F* + *L*_lig_) across *K* Pairformer layers (*K* = 64 in Boltz-2^31^; *K* = 48 in Protenix ^28,29^ and OpenFold3 ^30^). Each layer updates single representations *s* = [ *s*_*F*_; *s*_*L*_] and pair representations *z* = [[*z*_*FF*_, *z*_*FL*_], [*z*_*LF*_, *z*_*LL*_]]. Without retraining model weights, TaiFoldHT partitions inference into a one-time target precomputation and per-ligand cached replay across the first *K*_*c*_ layers (1-based indices 1 … *K*_*c*_). As a reference configuration for 80 GiB GPUs, Boltz-2 caches *K*_*c*_ = 48 layers (leaving layers 49 … 64 unfrozen) for *F* ≤ 780, and lowers cache depth to *K*_*c*_ = 40 (24 layers unfrozen) for 780 < *F* ≤ 900. These token thresholds preserve GPU memory residency and scale directly with available GPU memory according to the byte formula below. In our benchmarks, *K*_*c*_ = 40 applied deterministically to DEKOIS 2.0 PI3K*γ* (841 tokens) and CASP16 Autotaxin (target L3000; 846 tokens). ProtenixHT and OpenFold3HT cache *K*_*c*_ = 40 of *K* = 48 layers, leaving eight terminal layers unfrozen. During target precomputation (*u*_conv_), the receptor-only input executes full *K*-layer warmup recycles and stores representations from layers 1 … *K*_*c*_ of the final pass (*u* = 3 for Boltz-2 and OpenFold3; *u* = 9 for Protenix). Cached states then initialize *c*-cycle candidate replay (*c* = 3 in TaiFoldHT and ProtenixHT; *c* = 1 in TaiFoldHT-VS and OpenFold3HT), followed by *S*_diff_-step coordinate diffusion across *M* samples per ligand (Supplementary Methods).

In Boltz-2 (*c*_*z*_ = 128, *c*_*s*_ = 384), each cached layer stores 10 receptor pair representations of shape [1, *F, F*, 128] and four single representations of shape [1, *F*, 384] in 16-bit brain floating-point (BF16) format. Total cache size equals 122,880*F*^2^ + 147,456*F* bytes at *K*_*c*_ = 48 (61.76 GiB at *F* = 734; 213.42 GiB at *F* = 1,365). At *K*_*c*_ = 40, cache size decreases to 102,400*F*^2^ + 122,880*F* bytes (68.35 GiB at *F* = 846; Supplementary Methods). Upon loading onto GPU memory, unused intermediates are pruned and attention keys, values, pair biases, and triangle projections are pre-arranged for replay. Across layers 1 … *K*_*c*_, candidate replay holds *s*_*F*_ and *z*_*FF*_ fixed (Δ*z*_*FF*_ = 0) while updating only protein–ligand and intra-ligand pair blocks (*FL, LF*, and *LL*) via triangular multiplication and triangular attention against cached *FF* projections without omitting cross terms. In each cached layer, sequence attention updates *s*_*L*_ over concatenated target and ligand keys and values, and the pair transition acts solely on these ligand-coupled pair blocks. Full bidirectional updates over all *N* tokens then resume across terminal layers *K*_*c*_ + 1 … *K*, reducing per-layer complexity in cached layers from O(*N*^3^*c*_*z*_) to 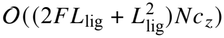. In the optional cross-cycle update evaluated on FoldBench (`res_carry`; Supplementary Table 2), cycle 1 records the initial receptor representations 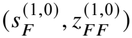 prior to Pairformer layer 1 after embedding, template, MSA, and recycling normalization. On subsequent cycles *r* ≥ 2, the updated shifts prior to Pairformer layer 1, 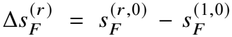 and 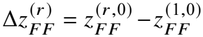, are added directly to (*s*_*F*_, *z*_*FF*_) with weight *α* = 1.0 upon entering layer *K*_*c*_ + 1.

Inference runs in persistent GPU sessions using mixed-precision BF16 Pairformer computation alongside 32-bit floating-point (FP32) precision for cached contractions, sequence attention, coordinate diffusion, and noise schedules on 80 GiB Moore Threads MTT S5000 GPUs. On 80 GiB GPUs, caches remain resident in GPU memory up to ∼800 tokens (*K*_*c*_ = 48) or ∼900 tokens (*K*_*c*_ = 40) and spill to CPU memory above these sizes. Before replay, a cryptographic checksum verifies target identity, sequence, MSA, templates, fixed cofactors, model checkpoint, warmup schedule, and cache depth, aborting on any mismatch.

### Affinity scoring without coordinate diffusion in TaiFoldHT-VS and TaiFold-vinaHT

TaiFoldHT-VS pairs single-cycle cached co-folding (*K*_*c*_ = 48, or *K*_*c*_ = 40 for 780 < *F* ≤ 900; *c* = 1, *S*_diff_ = 20 FP32 steps, *M* = 1) with affinity scoring that skips coordinate diffusion (Aff-0). Aff-0 bypasses the 200-step coordinate diffusion rollout inside the Boltz-2 affinity module and routes Pass-1 predicted coordinates directly into the affinity checkpoint. This pass applies the official 200-residue pocket cropper, six pocket Pairformer passes (five recycles), and dual FP32 affinity heads. Whenever mixed-precision BF16 Pairformer execution yields a non-finite affinity output, Pass-2 is automatically re-evaluated in pure FP32 precision (Auto-FP32), eliminating all numerical overflow failures in TaiFoldHT-VS (Supplementary Table 11).

For large receptors exceeding GPU cache capacity (>800– 900 tokens) or low-memory GPUs, TaiFold-vinaHT couples AutoDock Vina 1.2.7^10^ docking with compact precomputed receptor Pairformer representations. Across tested targets, TaiFold-vinaHT required 2.8–4.4 GiB peak GPU memory up to 734 tokens and 5.4–5.6 GiB up to 1,365 tokens. Across DEKOIS 2.0, MF-PCBA, and CASP16, rigid receptor PDBQT files were prepared with Open Babel ^50^ (`obabel -xr`) from holo complexes predicted by Boltz-2 using co-crystal ligands or the most potent MF-PCBA assay binder. Candidate ligands were embedded in 3D with RDKit ^51,52^ and converted to PDBQT format using Open Babel and Meeko ^53^. Each ligand was docked within a 20 × 20 × 20 Å cubic box centered on the reference ligand centroid at exhaustiveness 8 (up to nine modes, retaining the top pose). A single receptor-only pass through the full-length Boltz-2 Pairformer stack records receptor states (*s, z*) and recycling projections (*b*_*s*_, *b*_*z*_). Each docked pose is then cropped around the pocket (up to 256 tokens and 2,048 atoms) and updated across six pocket Pairformer passes via *s* ← *s* +*b*_*s*_ ⊙*m*_prot_ and *z* ← *z* +*b*_*z*_ ⊙ (*m*_prot_ ⊗*m*_prot_), where *m*_prot_ masks receptor tokens. Finally, the affinity heads score the complex in FP32 without coordinate diffusion (Supplementary Methods).

### Structural benchmarks and cross-model transfer

Structural accuracy and cross-architecture transfer were evaluated on FoldBench ^33^ (*n* = 200 X-ray complexes across 142 sequence clusters at 90% identity; 119 cofactor- or metal-bound and 81 protein-only complexes) and Runs N’ Poses ^18^ (*n* = 353). On FoldBench, all models ran without templates using native MSAs capped at 8,192 sequences, five FP32 diffusion samples per complex, and matched seeds in persistent sessions (BF16 Pairformer layers, FP32 diffusion). Cross-architecture transfer evaluated Boltz-2 v2.2.1^31^ (TaiFoldHT: 48/64 layers cached, *c* = 3, *S*_diff_ = 20), Protenix v2.0.0^28,29^ (ProtenixHT: 40/48 cached, *c* = 3, *S*_diff_ = 20), and OpenFold3 v0.4.5^30^ (OpenFold3HT: 40/48 cached, *c* = 1, *S*_diff_ = 50). Each cached model was compared against its unmodified 200-step baseline and an uncached control with matched diffusion steps (*c* = 4, *S*_diff_ = 20 for Boltz-2; *c* = 3, *S*_diff_ = 20 for Protenix; *c* = 1, *S*_diff_ = 50 for OpenFold3). Speedups were further stratified by receptor length (*P* < 250, 250 ≤ *P* < 400, and *P* ≥ 400 tokens; Supplementary Table 8). In OpenFold3HT, four mathematically exact implementation refinements (FP32 diffusion conditioning and noise schedules, per-rollout caching of step-invariant conditioning projections, compact active pair-slice storage, and fixed attention chunk sizes) removed redundant overhead without altering outputs (Supplementary Methods). PDB release dates (18 January 2023 to 30 October 2024) confirmed that all 200 FoldBench complexes postdate the Protenix and OpenFold3 training cutoffs (30 September 2021), and 158 (115 clusters) postdate the Boltz-2 cutoff (1 June 2023). Excluding three covalent FAD complexes (8CKQ, 8CM2, and 8CLW) left cross-model parity unchanged.

On FoldBench, we evaluated Boltz-2 across *K*_*c*_ ∈ {32, 40, 48, 52, 56, 60} (*c* = 3, *S*_diff_ = 20) and compared cofactor-aware caching (retaining structural metals and cofactors in fixed target token order) against protein-only caching. Additional ablations tested 30-step diffusion, single-cycle replay, rigid unbound receptor freezing (also evaluated in Protenix and OpenFold3; Supplementary Fig. 3), and cross-cycle residual updates (Supplementary Table 1 and Supplementary Table 2). Induced-fit pocket plasticity was stratified by predicted apo-to-crystal pocket C*α* RMSD (≤ 1.25 Å, *n* = 47; 1.25–2.0 Å, *n* = 93; > 2.0 Å, *n* = 60). Warmup and candidate recycling convergence (*u* ∈ {0 … 3}, *c* ∈ {1 … 16}) were profiled on 32 complexes stratified across pocket C*α* RMSD (< 1.0, 1.0–2.0, and ≥ 2.0 Å). On Runs N’ Poses (*n* = 353, five 20-step samples), TaiFoldHT (*K*_*c*_ = 48, *c* = 3 and *c* = 2) was compared against Boltz-2 (*c* = 4, *S*_diff_ = 200). Accuracy was stratified across nine SuCOS-by-pocket-coverage similarity bins (pooling 0%–20% and 20%–30% into 0%–30% in Fig. 2d) and assembly stoichiometry (Supplementary Fig. 1 and Supplementary Table 3). Steady-state homodimer accuracy and speed were additionally benchmarked across 32 ligands on SARS-CoV-2 Mpro (PDB 7VH8; Supplementary Table 7). Across all structural benchmarks, OpenStructure ^39,54^ computed pocket-aligned, symmetry-corrected L-RMSD and LDDT-PLI. Joint success required L-RMSD < 2.0 Å and LDDT-PLI > 0.8 on the same sample, and intermolecular clashes were counted at heavy-atom distances < 0.9 Å (severe) and < 1.5 Å.

### Virtual screening and binding affinity benchmarks

In virtual screening benchmarks, compounds were ranked by descending predicted binding probability (`affinity_probability_binary`), breaking ties by lower predicted log_10_ IC_50_. DEKOIS 2.0^34^ comprises 79 targets (93,200 ligands) modeled without templates using ColabFold ^55^ MMseqs2 MSAs across 82 chains, with 841-token PI3K*γ* run at *K*_*c*_ = 40. TaiFoldHT-VS scored 93,195 ligands after five RDKit decoy conformer failures. AutoDock Vina and the paired Boltz-2 reference ^31^ evaluated 93,163 ligands (3,157 actives and 90,006 decoys) after 37 docking preparation failures (35 decoys and two actives). Using clean MSAs, TaiFold-vinaHT scored 93,157 ligands (3,157 actives and 90,000 decoys; five additional decoy conformer failures, one non-finite decoy excluded, and 15 Auto-FP32 recoveries; Supplementary Table 4). Paired comparisons were conducted across all 79 targets and verified on the shared 93,157-ligand intersection, as ligand counts differed by at most 0.041% between methods (at most 0.046% attrition relative to the 93,200-ligand catalog). Enrichment was quantified via ROC AUC, PR AUC, BEDROC ^41^ (*α* = 80.5), and EF 1%.

For MF-PCBA ^35^, starting from the 10 Boltz-2 bioassays, the published Boltzina study ^32^ excluded PubChem AIDs 489030 (missing pocket structure) and 485273 (ligands exceeding the AutoDock Vina atom limit). We additionally excluded AID 743445 owing to a 37.789 Å docking-box offset and 49,995 zero-score ligands in the source docking benchmark, yielding seven shared bioassays (AIDs 2097, 2650, 485317, 493091, 504329, 588549, and 588689; 349,716 compounds, 4,003 actives). Across these seven assays, we compared against published Boltzina metrics using macro AP, ROC AUC, BEDROC (*α* = 80.5 and 20), and expected enrichment factors (0.5%– 10%; Supplementary Fig. 6 and Supplementary Table 5). The CASP16^36^ affinity benchmark (*n* = 140) comprised Chymase (target L1000, *n* = 17, *K*_*c*_ = 48) and Autotaxin (target L3000, *n* = 123, 846 tokens, *K*_*c*_ = 40, preserving 11-chain stoichiometry across five dual-copy ligands). Continuous predictions *y* = log_10_ (IC_50_/*μ*M) were converted to binding free energies via the official CASP16 300 K relation Δ*G* = 1.3726 (*y* − 6) kcal mol^−1^, evaluated by sample-weighted and per-target Pearson *r*, Spearman *ρ*, Kendall *τ*_*b*_, MAE, and root-mean-square error (RMSE); sample-weighted summaries across all five metrics (including RMSE) denote the ligand-count-weighted average of per-target values, (123 *M*_L3000_ + 17 *M*_L1000_)/140. Controlled Pass-2 ablations compared Aff-0 against 8-step truncated diffusion and the 200-step affinity diffusion baseline (Supplementary Fig. 4 and Supplementary Table 6).

### Speed scaling and memory profiling

Runtime scaling evaluated six GPU-resident targets spanning 205–734 tokens (PubChem AIDs 485317, 493091, 2097, 588549, and PDB 8DZ2, 9FHK) on a dedicated 80 GiB MTT S5000 GPU using BF16 Pairformer layers and FP32 diffusion and affinity scoring. After one warmup ligand, each target ran three replicates of eight length-matched ligands for Boltz-2 and 32 ligands for TaiFoldHT-VS and TaiFold-vinaHT, with eight-ligand controls confirming identical speedups (Supplementary Table 7). AutoDock Vina 1.2.7^10^ ran with one CPU thread per process across four workers. Above 800 tokens, structure co-folding latency and cache footprints were profiled on CASP16 Autotaxin (846 tokens) and PubChem AID 743445 (1,365 tokens, using its clean sequence and MSA). We compared CPU memory offloading at *K*_*c*_ = 48 (82.02 and 213.42 GiB) against GPU-resident adaptive caching at *K*_*c*_ = 40 (68.35 GiB on Autotaxin) and TaiFold-vinaHT. Peak GPU memory for TaiFold-vinaHT reached only 5.40 GiB at 846 tokens and 5.58 GiB at 1,365 tokens (Supplementary Fig. 2 and Supplementary Table 7). Software versions comprised PyTorch 2.9.1^56^, PyTorch Lightning 2.5.0, AutoDock Vina 1.2.7^10^, OpenStructure ^39,54^, PoseBusters ^17^ v0.6.5, UCSF ChimeraX 1.11.1^40^, and RDKit 2026.3.3^51^.

### Three-stage ZINC22 virtual screening pipeline

The three-stage virtual screen targeted 18 co-crystal structures representing 17 unique proteins (Werner syndrome helicase, WRN, evaluated on PDB 8PFO and 9S18; complete target metadata in Supplementary Table 12). In Stage 1, DrugCLIP ^19,20^ screened ∼355 million ZINC22^1^ compounds per target (6,382,116,306 evaluations total) against each crystallographic pocket and retained the top 5,000 unique compounds per target. In Stage 2, pocket-guided TaiFoldHT-VS (*K*_*c*_ = 48, *c* = 1, *S*_diff_ = 20, *M* = 1 with Aff-0) scored 89,985 candidates and 18 co-crystal ligands with zero NaNs, after 15 RDKit ETKDG ^52^ conformer failures on strained polycycles. Keeping receptor atoms unfrozen, pocket-guided initialization initializes receptor coordinates from the reference crystal structure and centers the ligand at the pocket centroid. Initial diffusion noise is scaled by 0.1× without random rigid-body augmentation, and denoising runs over the final window from *t*_0_/*T* = 0.6 (eight effective steps). In Stage 2, 9RS0 (22% missing crystallographic residues) used *t*_0_/*T* = 0.4, before returning to 0.6 in Stage 3 (Supplementary Methods).

Stage-2 candidates were ranked per target by descending predicted binding probability (breaking ties by lower predicted log_10_ IC_50_). In Stage 3, the top 500 candidates per target and 18 co-crystal references (9,018 complexes, 45,090 poses; zero NaNs or pose errors) underwent five-sample TaiFoldHT refinement (*K*_*c*_ = 48, *c* = 3, *S*_diff_ = 20, *M* = 5, *t*_0_/*T* = 0.6). Aff-0 scored the top-confidence pose (`model_0`, ranked by 0.8 pLDDT_complex_ + 0.2 ipTM), yielding 900 Top-50 shortlisted candidates spanning 691 unique Murcko ^42^ scaffolds and 11 acyclic compounds (Supplementary Table 9). For targets with unmodeled crystal loops or multi-chain dimers, subtracting the matched receptor centroid and initializing unmodeled atoms at the nearest resolved residue stem on the same chain prevented origin clashes and preserved pocket localization (Supplementary Methods).

Internal negative controls sampled 100 lower-ranked compounds per target (uniformly from ranks 151–2,000 of a preliminary docking pool) against the 500 prioritized candidates across KRAS G12D, TP53 Y220C, and QPCT. Excluding two overlapping TP53 Y220C entries (`9S9O_U01770` and `9S9O_U01089`) yielded disjoint control sets (*n* = 100, 98, and 100) scored with pocket-guided Stage-2 TaiFoldHT-VS. In addition, 453 paired ligands (top 150 candidates plus co-crystal ligand per target) were scored blindly with uncached Boltz-2 (Supplementary Fig. 5 and Supplementary Table 9). Structural and medicinal chemistry evaluations applied PoseBusters ^17^ (v0.6.5, 25 checks, reporting both `model_0` and the highest-confidence valid pose among five samples, `best-valid-of-5`) alongside RDKit ^51^ QED ^45^, SA ^46^, Lipinski ^43^, PAINS ^44^, Murcko scaffolds, and ECFP4^47^ Tanimoto similarity. A composite five-criteria filter required chemical validity, absence of internal clashes, protein volume clearance, Lipinski compliance, and PAINS clearance (Supplementary Table 9). In Fig. 5f, continuous affinity predictions *y* = log_10_ (IC_50_/*μ*M) are converted at 298.15 K via Δ*G* = 1.364 (*y* − 6) kcal mol^−1^ following the default Boltz-2 convention. Heavy-atom pocket contact recall (≤ 4.5 Å) applied optimal chain-swap assignment on symmetric homodimers across the 10 single-pocket and eight multi-pocket targets.

### Statistical analysis

On FoldBench, 95% confidence intervals (CIs) used 2,000 cluster-bootstrap replicates across 142 sequence clusters (90% identity; seed 20261121), with two-sided McNemar tests for rigid receptor freezing comparisons. Runs N’ Poses bin CIs used 2,000 bootstrap replicates. Reported speedups on FoldBench, Runs N’ Poses, and cross-architecture benchmarks denote paired per-complex medians (medians of per-complex runtime ratios rather than ratios of cohort medians), whereas runtime scaling speedups report ratios of per-target median ligand runtimes across replicates. DEKOIS 2.0 (79 targets; seed 20261122), MF-PCBA assay differences, CASP16 affinity metrics, and runtime CIs used 10,000 paired bootstrap replicates. Two-sided Wilcoxon signed-rank tests evaluated paired differences on DEKOIS 2.0 and Stage-3 versus Stage-2 PoseBusters pass rates across 18 targets and 17 unique proteins. Two-sided Mann–Whitney *U* tests evaluated unpaired comparisons between prioritized candidates (*n* = 500) and negative controls (*n* = 100 or 98), and between single-pocket (*n* = 10) and multi-pocket (*n* = 8) targets. All reported *P* values are two-sided and nominal (unadjusted for multiple comparisons across prespecified benchmark contrasts), computed in Python using SciPy and NumPy. Pass rates in Fig. 5d show 95% Wilson CIs reflecting pooled binomial uncertainty alongside target-level Wilcoxon tests. MF-PCBA expected enrichment factors distributed boundary hits uniformly across tied scores. Retrospective shortlist active recall was evaluated across all 79 DEKOIS 2.0 targets by reranking AutoDock Vina shortlists spanning 1.5%–100% of each library (Supplementary Table 10).

## Data Availability

All public benchmark datasets analyzed in this study are openly accessible via their original repositories, including the Protein Data Bank, FoldBench, Runs N’ Poses, DEKOIS 2.0, MF-PCBA (PubChem BioAssay AIDs 2097, 2650, 485317, 493091, 504329, 588549, and 588689), CASP16 affinity targets, and the ZINC22 make-on-demand catalog. Processed benchmark summary tables, cross-model outputs, and shortlisted screening candidate data generated in this study are available from the corresponding author upon reasonable request and will be made publicly available upon publication.

## Code Availability

The source code implementing TaiFoldHT, TaiFoldHT-VS, TaiFold-vinaHT, ProtenixHT, OpenFold3HT, and the benchmark evaluation scripts is available from the corresponding author upon reasonable request and will be made publicly available upon publication.

## References

1. Tingle, B. I. et al. ZINC-22 – a free multi-billion-scale database of tangible compounds for ligand discovery. J. Chem. Inf. Model. 63, 1166–1176 (2023).

2. Lyu, J. et al. Ultra-large library docking for discovering new chemotypes. Nature 566, 224–229 (2019).

3. Gorgulla, C. et al. An open-source drug discovery platform enables ultra-large virtual screens. Nature 580, 663–668 (2020).

4. Sadybekov, A. A. et al. Synthon-based ligand discovery in virtual libraries of over 11 billion compounds. Nature 601, 452–459 (2022).

5. Kaplan, A. L. et al. Bespoke library docking for 5-HT2A receptor agonists with antidepressant activity. Nature 610, 582–591 (2022).

6. Bender, B. J. et al. A practical guide to large-scale docking. Nat. Protoc. 16, 4799–4832 (2021).

7. Shoichet, B. K. Virtual screening of chemical libraries. Nature 432, 862–865 (2004).

8. Zhou, G. et al. An artificial intelligence accelerated virtual screening platform for drug discovery. Nat. Commun. 15, 7761 (2024).

9. Trott, O. & Olson, A. J. AutoDock Vina: improving the speed and accuracy of docking with a new scoring function, efficient optimization, and multithreading. J. Comput. Chem. 31, 455–461 (2010).

10. Eberhardt, J., Santos-Martins, D., Tillack, A. F. & Forli, S. AutoDock Vina 1.2.0: new docking methods, expanded force field, and Python bindings. J. Chem. Inf. Model. 61, 3891–3898 (2021).

11. Friesner, R. A. et al. Glide: a new approach for rapid, accurate docking and scoring. 1. Method and assessment of docking accuracy. J. Med. Chem. 47, 1739–1749 (2004).

12. McNutt, A. T. et al. GNINA 1.0: molecular docking with deep learning. J. Cheminform. 13, 43 (2021).

13. Corso, G., Stärk, H., Jing, B., Barzilay, R. & Jaakkola, T. DiffDock: diffusion steps, twists, and turns for molecular docking. In International Conference on Learning Representations (ICLR) (2023).

14. Stärk, H., Ganea, O.-E., Pattanaik, L., Barzilay, R. & Jaakkola, T. EquiBind: geometric deep learning for drug binding structure prediction. In Proceedings of the 39th International Conference on Machine Learning (ICML), vol. 162, 20503–20521 (2022).

15. Lu, W. et al. DynamicBind: predicting ligand-specific protein–ligand complex structure with a deep equivariant generative model. Nat. Commun. 15, 1071 (2024).

16. Cao, D. et al. SurfDock is a surface-informed diffusion generative model for reliable and accurate protein–ligand complex prediction. Nat. Methods 22, 310–322 (2025).

17. Buttenschoen, M., Morris, G. M. & Deane, C. M. PoseBusters: AI-based docking methods fail to generate physically valid poses or generalise to novel sequences. Chem. Sci. 15, 3130–3139 (2024).

18. Škrinjar, P. et al. Evaluating generalization in protein–ligand cofolding methods. Nat. Struct. Mol. Biol. 33, 782–794 (2026).

19. Gao, B. et al. DrugCLIP: contrastive protein–molecule representation learning for virtual screening. Adv. Neural Inf. Process. Syst. 36, 44595–44614 (2023).

20. Jia, Y. et al. Deep contrastive learning enables genome-wide virtual screening. Science 391, eads9530 (2026).

21. Singh, R., Sledzieski, S., Bryson, B., Cowen, L. & Berger, B. Contrastive learning in protein language space predicts interactions between drugs and protein targets. Proc. Natl. Acad. Sci. U.S.A. 120, e2220778120 (2023).

22. Jumper, J. et al. Highly accurate protein structure prediction with AlphaFold. Nature 596, 583–589 (2021).

23. Krishna, R. et al. Generalized biomolecular modeling and design with RoseTTAFold All-Atom. Science 384, eadl2528 (2024).

24. Bryant, P., Kelkar, A., Guljas, A., Clementi, C. & Noé, F. Structure prediction of protein–ligand complexes from sequence information with Umol. Nat. Commun. 15, 4536 (2024).

25. Abramson, J. et al. Accurate structure prediction of biomolecular interactions with AlphaFold 3. Nature 630, 493–500 (2024).

26. Wohlwend, J. et al. Boltz-1: democratizing biomolecular interaction modeling. Preprint at bioRxiv 10.1101/2024.11.19.624167 (2024).

27. Chai Discovery et al. Chai-1: decoding the molecular interactions of life. Preprint at bioRxiv 10.1101/2024.10.10.615955 (2024).

28. ByteDance AML AI4Science Team et al. Protenix – advancing structure prediction through a comprehensive AlphaFold3 reproduction. Preprint at bioRxiv 10.1101/2025.01.08.631967 (2025).

29. Zhang, Y. et al. Protenix-v2: broadening the reach of structure prediction and biomolecular design. Preprint at bioRxiv 10.64898/2026.04.10.717613 (2026).

30. The OpenFold3 Team. OpenFold3-preview (v0.4.5). Zenodo 10.5281/zenodo.21901273 (2026).

31. Passaro, S. et al. Boltz-2: towards accurate and efficient binding affinity prediction. Preprint at bioRxiv 10.1101/2025.06.14.659707 (2025).

32. Furui, K. & Ohue, M. Boltzina: efficient and accurate virtual screening via docking-guided binding prediction with Boltz-2. Preprint at arXiv 10.48550/arXiv.2508.17555 (2025).

33. Xu, S. et al. Benchmarking all-atom biomolecular structure prediction with FoldBench. Nat. Commun. 17, 442 (2026).

34. Bauer, M. R., Ibrahim, T. M., Vogel, S. M. & Boeckler, F. M. Evaluation and optimization of virtual screening workflows with DEKOIS 2.0 – a public library of challenging docking benchmark sets. J. Chem. Inf. Model. 53, 1447–1462 (2013).

35. Buterez, D., Janet, J. P., Kiddle, S. J. & Liò, P. MF-PCBA: multifidelity high-throughput screening benchmarks for drug discovery and machine learning. J. Chem. Inf. Model. 63, 2667–2678 (2023).

36. Gilson, M. K. et al. Assessment of pharmaceutical protein–ligand pose and affinity predictions in CASP16. Proteins 94, 249–266 (2026).

37. Berman, H. M. et al. The Protein Data Bank. Nucleic Acids Res. 28, 235–242 (2000).

38. Zhao, Y. et al. Crystal structure of SARS-CoV-2 main protease in complex with protease inhibitor PF-07321332. Protein Cell 13, 689–693 (2022).

39. Mariani, V., Biasini, M., Barbato, A. & Schwede, T. lDDT: a local superposition-free score for comparing protein structures and models using distance difference tests. Bioinformatics 29, 2722–2728 (2013).

40. Meng, E. C. et al. UCSF ChimeraX: tools for structure building and analysis. Protein Sci. 32, e4792 (2023).

41. Truchon, J.-F. & Bayly, C. I. Evaluating virtual screening methods: good and bad metrics for the “early recognition” problem. J. Chem. Inf. Model. 47, 488–508 (2007).

42. Bemis, G. W. & Murcko, M. A. The properties of known drugs. 1. Molecular frameworks. J. Med. Chem. 39, 2887–2893 (1996).

43. Lipinski, C. A., Lombardo, F., Dominy, B. W. & Feeney, P. J. Experimental and computational approaches to estimate solubility and permeability in drug discovery and development settings. Adv. Drug Deliv. Rev. 46, 3–26 (2001).

44. Baell, J. B. & Holloway, G. A. New substructure filters for removal of pan assay interference compounds (PAINS) from screening libraries and for their exclusion in bioassays. J. Med. Chem. 53, 2719–2740 (2010).

45. Bickerton, G. R., Paolini, G. V., Besnard, J., Mureşan, S. & Hopkins, A. L. Quantifying the chemical beauty of drugs. Nat. Chem. 4, 90–98 (2012).

46. Ertl, P. & Schuffenhauer, A. Estimation of synthetic accessibility score of drug-like molecules based on molecular complexity and fragment contributions. J. Cheminform. 1, 8 (2009).

47. Rogers, D. & Hahn, M. Extended-connectivity fingerprints. J. Chem. Inf. Model. 50, 742–754 (2010).

48. Hooper, C. et al. KVQuant: towards 10 million context length LLM inference with KV cache quantization. Adv. Neural Inf. Process. Syst. 37, 1270–1303 (2024).

49. Meng, C. et al. On distillation of guided diffusion models. In Proceedings of the IEEE/CVF Conference on Computer Vision and Pattern Recognition (CVPR), 14297–14306 (2023).

50. O’Boyle, N. M. et al. Open Babel: an open chemical toolbox. J. Cheminform. 3, 33 (2011).

51. Landrum, G. et al. RDKit: open-source cheminformatics (v2026.03.3). Zenodo 10.5281/zenodo.20446949 (2026).

52. Riniker, S. & Landrum, G. A. Better informed distance geometry: using what we know to improve conformation generation. J. Chem. Inf. Model. 55, 2562–2574 (2015).

53. Santos-Martins, D. et al. Meeko: molecule parametrization and software interoperability for docking and beyond. J. Chem. Inf. Model. 65, 13045–13050 (2025).

54. Biasini, M. et al. OpenStructure: an integrated software framework for computational structural biology. Acta Crystallogr. D 69, 701–709 (2013).

55. Mirdita, M. et al. ColabFold: making protein folding accessible to all. Nat. Methods 19, 679–682 (2022).

56. Ansel, J. et al. PyTorch 2: faster machine learning through dynamic Python bytecode transformation and graph compilation. In Proceedings of the 29th ACM International Conference on Architectural Support for Programming Languages and Operating Systems (ASPLOS), vol. 2, 929–947 (2024).

