## Supplementary Information for "Target-cached co-folding and diffusion compression for accelerated large-scale virtual screening"


#### Contents


**Supplementary Methods** **S1**

1. Indexing conventions, cofactor-aware caching, and $u_{\mathrm{conv}}$ precomputation S1
2. Cached tensor inventory, exact byte formula, and precision hygiene S2
3. One-way slice update equations and cross-recycle residual compensation (`res_carry`) S2
4. Coordinate-reusing affinity scoring (Aff-0), Auto-FP32, and TaiFold-vinaHT S3
5. Cross-model warm protocol and OpenFold3 optimizations S3
6. Holo-pocket anchoring, multi-chain missing-loop repair, and Stage-3 PoseBusters protocol S3

**Supplementary Tables** **S4**

- Supplementary Table 1 | FoldBench cache-depth sweep (cofactor-aware vs. protein-only), design ablations, plasticity strata, and 32-complex $u/c$ convergence S4
- Supplementary Table 2 | Zero-overhead cross-recycle boundary residual compensation (`res_carry`) and diffusion schedule ablation on FoldBench S5
- Supplementary Table 3 | Runs N’ Poses ($n = 353$) similarity-bin and stoichiometry stratification S5
- Supplementary Table 4 | DEKOIS 2.0 full 79-target benchmark (TaiFoldHT-VS vs. baselines) S6
- Supplementary Table 5 | MF-PCBA seven-assay full-library benchmark (349,716 candidates, 4,003 actives) S6
- Supplementary Table 6 | CASP16 blind binding affinity ($n = 140$) and controlled Pass-2 Aff-0 ablation S7
- Supplementary Table 7 | Unified warm GPU scaling (205–734 tokens), $>$800-token memory wall, and 7VH8 steady-state parity S7
- Supplementary Table 8 | Direct cross-model warm transfer and reduced-step net cache factorization ($n = 200$, 142 clusters) S8
- Supplementary Table 9 | ZINC22 18-target Stage-2 vs. Stage-3 stratification (`model_0` and `best-valid-of-5`), dimer initialization fix, and controls S9
- Supplementary Table 10 | Retrospective DEKOIS 2.0 depth-scaling validation S10
- Supplementary Table 11 | Canonical mode reproducibility specification and software stack S10
- Supplementary Table 12 | ZINC22 18-target screening cohort metadata and Fig. 5f representative candidates S11

**Supplementary Figures** **S12**

- Supplementary Figure 1 | Full Runs N’ Poses similarity stratification (0%–100%) and stoichiometry breakdown S12
- Supplementary Figure 2 | Beyond the 800-token GPU memory wall (Autotaxin and AID 743445) S13
- Supplementary Figure 3 | Rigid apo receptor freezing versus unfrozen few-step co-folding across three architectures S14
- Supplementary Figure 4 | Controlled Pass-2 affinity ablation: Aff-0 coordinate reuse versus 8-step truncated diffusion S15
- Supplementary Figure 5 | Stage-2 internal negative controls and uncached Boltz-2 parity in ZINC22 screening S16
- Supplementary Figure 6 | Per-assay semi-logarithmic ROC curves across seven MF-PCBA bioassays S17


#### Supplementary Methods

##### 1. Indexing conventions, cofactor-aware caching, and $u_{\mathrm{conv}}$ precomputation

Let a co-folding complex comprise $F = P + P_{\mathrm{fixed}}$ invariant target-environment tokens ($P$ protein receptor tokens plus $P_{\mathrm{fixed}}$ fixed non-query metal-ion and biological cofactor tokens included under cofactor-aware caching; $F = P$ for pure-protein targets) and $L_{\mathrm{lig}}$ candidate ligand tokens ($F \gg L_{\mathrm{lig}}$, total tokens $N = F + L_{\mathrm{lig}}$), with target index slice $\mathcal{F} = [0 : F)$ and ligand index slice $\mathcal{L} = [F : N)$. Let $K$ denote total Pairformer layers ($K = 64$ in Boltz-2; $K = 48$ in Protenix and OpenFold3), and let $K_c$ denote the number of cached early layers.

- **Default and adaptive cache depths**: On 80 GiB GPUs, canonical Boltz-2 modes (TaiFoldHT and TaiFoldHT-VS) use a reference schedule caching $K_c = 48$ (1-based early layers $1 \ldots 48$ frozen; terminal layers $49 \ldots 64$ unfrozen, leaving 16 bidirectional terminal layers) for $F \leq 780$, and adaptively switching to $K_c = 40$ (leaving 24 terminal layers) for $780 < F \leq 900$ to preserve GPU VRAM residency (thresholds scale with available device VRAM via the exact byte formula below; applied deterministically to DEKOIS 2.0 PI3K$\gamma$ at 841 tokens and CASP16 Autotaxin (target L3000) at 846 tokens). ProtenixHT and OpenFold3HT default to $K_c = 40$ out of $K = 48$ layers (leaving 8 unfrozen terminal layers).

- **Cofactor-aware fixed-environment input construction**: For multi-ligand complexes containing native catalytic metals or prosthetic cofactors (119 of 200 FoldBench complexes), precomputation builds a receptor-plus-cofactor YAML retaining protein chains and all invariant non-query cofactors and ions in fixed leading token order while removing only the query ligand chain; candidate replay aligns against full complex inputs sharing identical leading target tokens.

- **Converged-round ($u_{\text{conv}}$) precomputation**: Fixed-environment inputs execute full $K$-layer warmup passes on GPU with batch size 1 and store representations from early layers $1 \ldots K_c$ of the final converged pass ($u = 3$ for 4-cycle Boltz-2 and OpenFold3; $u = 9$ for 10-cycle Protenix), transferring converged multi-recycle receptor geometry into 1-cycle (TaiFoldHT-VS, OpenFold3HT) or 3-cycle (TaiFoldHT, ProtenixHT) candidate replay.

#### 2. Cached tensor inventory, exact byte formula, and precision hygiene

During target recording, Boltz-2 caches $K_c$ layer dictionaries in CPU `bfloat16` (2 bytes per element; $c_s = 384$, $c_z = 128$), storing 10 pair tensors of shape $[1, F, F, 128]$ (`z_in`, 4 triangle `z_stages`, `transition_z`, and 4 `triangle_projection_cache` tensors) and 4 single tensors of shape $[1, F, 384]$ (`s_in`, `s_out`, and sequence-attention `k, v`):

$$\text{Bytes per layer} = 10 \times 128 \times 2\,F^2 + 4 \times 384 \times 2\,F = 2{,}560\,F^2 + 3{,}072\,F$$

Across $K_c = 48$ and $K_c = 40$ layers (plus negligible metadata):

$$\text{Total bytes } (K_c = 48) = 122{,}880\,F^2 + 147{,}456\,F, \qquad \text{Total bytes } (K_c = 40) = 102{,}400\,F^2 + 122{,}880\,F$$

At $F = 734$ (PDB 9FHK, $K_c = 48$), this equals 66,310,569,984 B = **61.76** GiB; at $F = 846$ (CASP16 Autotaxin, $K_c = 40$), 73,393,274,880 B = **68.35** GiB; and at $F = 1{,}365$ (MF-PCBA AID 743445), **213.42** GiB ($K_c = 48$) or **177.85** GiB ($K_c = 40$). Upon GPU-resident preparation, unused intermediate buffers are pruned (retaining `s_out`, the sequence-attention key/value cache, and the pair-projection caches across layers $1 \ldots K_c$, together with the single terminal layer-$K_c$ exit pair tensor `z_out` $\equiv z_{FF}^{\text{exit},K_c}$), while attention biases, keys, and values are pre-projected and triangle projections are transposed to $[1, 128, F, F]$. Standard execution runs inside persistent warm workers (mixed-precision BF16 Pairformer execution; strict `float32` cache replay, cached pair contractions, sequence attention, diffusion sampling, and noise schedules) verified by canonical JSON SHA-256 `CacheKey` digests.

#### 3. One-way slice update equations and cross-recycle residual compensation (`res_carry`)

Define dynamic ligand-coupled pair slices $\mathcal{R} = \{(0 : F,\ F : N),\ (F : N,\ 0 : N)\} \equiv \{FL,\ LF,\ LL\}$ over $L_{\text{lig}}$ ligand tokens. Across cached early layers $\ell \in \{1, \ldots, K_c\}$:

1. **Triangle Multiplication (`outgoing` and `incoming`)**: Dynamic blocks $\mathcal{R}$ are layer-normalized, gated-projected into $(a_{\text{dyn}}, b_{\text{dyn}})$, and contracted against concatenated cached projections $(a_{FF}, b_{FF})$ along the contraction axis without discarding any cross term, leaving $\Delta z_{FF} \equiv 0$.

2. **Triangle Attention (`starting` and `ending`)**: Row-chunked attention computes updates solely for queries in $\mathcal{R}$ against concatenated keys, values, and biases from $z_{FF}$, leaving $\Delta z_{FF} \equiv 0$.

3. **Pair and Single Updates**: Pair transitions update only $\mathcal{R}$ before restoring $z_{FF} \leftarrow z_{FF}^{\text{exit},K_c}$ at layer $K_c$; ligand single queries $Q_L$ attend over concatenated $[K_F^{\text{cache}}, K_L]$ and $[V_F^{\text{cache}}, V_L]$ with pair bias from $[z_{LF}, z_{LL}]$ to update $s_L$, keeping $s_F$ unchanged.

Over terminal layers $\ell \in \{K_c + 1, \ldots, K\}$, full bidirectional $(F + L_{\text{lig}}) \times (F + L_{\text{lig}})$ updates resume. Because cached-layer updates still contract over all $N$ indices while restricting updated pair entries from $N^2$ to $2FL_{\text{lig}} + L_{\text{lig}}^2$, per-layer cached FLOPs scale as $O((2FL_{\text{lig}} + L_{\text{lig}}^2)Nc_z)$.

- **Optional cross-recycle boundary residual compensation (`res_carry`)**: Because candidate recycling $r = 1 \ldots c$ re-enters at layer $K_c + 1$ with frozen cached receptor representations, baseline replay bypasses cross-cycle receptor recycle feedback prior to layer $K_c + 1$. Enabling `res_carry` ($\alpha = 1.0$; evaluated separately in Main Results and Supplementary Table 2 without modifying default figures) records the cycle-1 receptor entry baseline $(s_F^{(1,0)}, z_{FF}^{(1,0)})$ prior to Pairformer layer 1 (after initial embedding, template, MSA, and recycle-norm/projection initialization), computes on subsequent cycles $r \geq 2$ the entry-state shift after recycle-norm/projection feedback and MSA update prior to layer 1,

$$\Delta s_F^{(r)} = s_F^{(r,0)} - s_F^{(1,0)}, \qquad \Delta z_{FF}^{(r)} = z_{FF}^{(r,0)} - z_{FF}^{(1,0)},$$

  and adds $\alpha \Delta s_F^{(r)}$ and $\alpha \Delta z_{FF}^{(r)}$ directly to $(s_F, z_{FF})$ upon entering layer $K_c + 1$ on cycles $r \geq 2$ with zero runtime overhead.

#### 4. Coordinate-reusing affinity scoring (Aff-0), Auto-FP32, and TaiFold-vinaHT

- **Pass-2 Aff-0 coordinate reuse**: TaiFoldHT-VS disables Pass-2 affinity coordinate diffusion and forwards Pass-1 predicted complex coordinates directly into Boltz-2’s official 200-residue pocket cropper (`recycling_steps = 5`, 6 forward passes) and dual affinity ensemble heads in FP32, reducing Pass-2 runtime from $\sim 48$ s to $\sim 4.1$ s.

- **Auto-FP32 precision recovery**: Whenever Pass-2 BF16 Pairformer execution produces any non-finite affinity prediction, the worker re-runs Pass-2 automatically in pure FP32 precision (zero residual NaNs in scored outputs across 22 DEKOIS TaiFoldHT-VS, 15 DEKOIS TaiFold-vinaHT [with one non-finite decoy excluded], 52 MF-PCBA, 17 ZINC22 Stage-2, and 4 ZINC22 Stage-3 triggers).

- **Low-memory mode TaiFold-vinaHT**: For receptors $>$ 800–900 tokens or memory-constrained GPUs (2.8–4.4 GiB peak VRAM across 205–734 tokens [2,912–4,513 MiB]; 5.40 GiB [5,528 MiB] at 846 tokens; 5.58 GiB [5,710 MiB] at 1,365 tokens), AutoDock Vina 1.2.7 (exhaustiveness of 8, $20 \times 20 \times 20$ Å box, 4 CPU workers) supplies docked poses that are cropped (maximum 256 tokens and 2,048 atoms), injected across six pocket Pairformer passes with compact full-protein recycle projections $(b_s, b_z)$, and scored without Pass-2 diffusion.

#### 5. Cross-model warm protocol and OpenFold3 optimizations

All cross-model comparisons on FoldBench ($n = 200$, 142 clusters, template-free native MSAs up to 8,192 sequences, 5 diffusion samples, identical per-system seeds) executed inside persistent warm workers using mixed-precision BF16 Pairformer layers and strict `float32` diffusion. In **OpenFold3HT**, four optimizations eliminated non-diffusion bottlenecks with exact mathematical equivalence: (i) keeping mixed-precision BF16 Pairformer computation active while casting diffusion conditioning inputs and noise schedules to FP32 during coordinate sampling; (ii) precomputing step-invariant diffusion conditioning representations once per rollout, removing 95–98% of redundant $\mathcal{O}(N^2)$ transitions; (iii) storing only the two active receptor pair projections (cutting BF16 pair-cache storage by 37.5% and contributing to a 63.6% total reduction from the unoptimized FP32 baseline of 22.56 GiB to 8.22 GiB in BF16 on PDB 7ZW8 [327 residues]); and (iv) using fixed attention chunk sizes while enabling fast metadata validation.

#### 6. Holo-pocket anchoring, multi-chain missing-loop repair, and Stage-3 PoseBusters protocol

- **Unfrozen soft anchoring**: ZINC22 screening centers the ligand at the reference crystallographic pocket centroid with receptors unfrozen, scales initial coordinate noise to $0.1\times$ with random rigid-body augmentation disabled, and restricts denoising to the final noise window starting at fractional time $t_0/T = 0.6$ (eight effective denoising steps) across all 18 targets in Stage 3 (and 17/18 targets in Stage 2, whereas 9RS0 with 22% missing crystallographic residues used $t_0/T = 0.4$ in Stage 2 to avoid pocket clashes).

- **Dimer centroid centering and chain-aware stem initialization**: When reference crystal coordinates contain unmodeled missing loops or termini, the matched receptor centroid $\mu_{\text{ref}} = \text{mean}(\mathbf{x}_{\text{ref}}[\mathcal{M}])$ (where $\mathcal{M}$ indexes the matched receptor heavy atoms) is subtracted from both $\mathbf{x}_{\text{ref}}$ and pocket center, and every unmatched non-padding receptor atom is initialized at its nearest same-chain matched residue stem instead of origin $(0, 0, 0)$.

- **Dual PoseBusters reporting, steric-clash definitions, and $\Delta G$ conversion**: Stage-3 refinement ($M = 5$) ranks predicted structures by internal confidence ($0.8\,\text{pLDDT}_{\text{complex}} + 0.2\,\text{ipTM}$); `model_0` denotes the top-confidence structure, whereas `best-valid-of-5` denotes the highest-confidence sample passing all 25 PoseBusters v0.6.5 checks. The five-gate composite pass requires chemical validity, no intramolecular clashes, protein-volume clearance, Lipinski compliance, and PAINS clearance. Intermolecular steric clashes in Supplementary Tables 1–2 denote ligand–receptor heavy-atom distances $<$ 0.9 Å (severe) and $<$ 1.5 Å. CASP16 evaluations convert continuous affinity predictions $y = \log_{10}(\text{IC}_{50}/\mu\text{M})$ via official 300 K scaling $\Delta G = 1.3726 \times (y - 6)$, whereas Fig. 5f cards use Boltz-2’s 298.15 K convention ($\Delta G = 1.364 \times (y - 6)$). Heavy-atom residue contact recall uses a $\leq 4.5$ Å cutoff with optimal chain-swap assignment on symmetric homodimers.

### Supplementary Tables

#### Supplementary Table 1 | FoldBench cache-depth sweep (cofactor-aware vs. protein-only), design ablations, plasticity strata, and 32-complex $u/c$ convergence

All FoldBench arms evaluate $n = 200$ complexes (142 sequence clusters at 90% identity; 119 fixed-cofactor/metal systems + 81 pure-protein systems; 5 samples, blind inference, 2,000-replicate cluster bootstrap 95% CIs, 0 NaNs). Reported speedups denote paired per-complex medians (medians of per-complex runtime ratios rather than ratios of cohort medians). Design ablations and apo-to-crystal $C\alpha$ RMSD strata use matched BF16 cofactor-aware warm execution; convergence profiling probes warmup pass $u \in \{0..3\}$ and candidate recycle $c \in \{1..16\}$ across 32 stratified complexes.

| Arm / Subset | Best-5 $< 2$ Å [95% CI] | Joint Any [95% CI] | Top-1 $< 2$ Å / Joint | Med L-RMSD (Å) / LDDT-PLI | Warm E2E (s) / Speedup | Clashes ($< 0.9$ / $< 1.5$ Å) |
| --- | --- | --- | --- | --- | --- | --- |
| **Boltz-2 Full (FP32, $S_{\text{diff}} = 200$)** | 76.00% [69.27, 82.14] | 70.00% [62.62, 76.77] | 73.0% / 65.5% | 0.803 / 0.901 | 32.43 / 0.91× | 4 / 77 |
| **Boltz-2 Full (BF16, $S_{\text{diff}} = 200$)** | 76.00% [69.27, 82.14] | 70.50% [63.13, 77.17] | 72.5% / 66.5% | 0.807 / 0.893 | 29.44 / 1.00× | 5 / 69 |
| **Boltz-2 Control (BF16, $c = 4, S_{\text{diff}} = 20$)** | 75.00% [68.09, 81.55] | 67.50% [60.00, 74.74] | 71.0% / 62.5% | 0.942 / 0.883 | 10.12 / 2.86× | 15 / 85 |
| **TaiFoldHT ($K_c = 32$, cofactor-aware)** | 72.50% [65.32, 79.40] | 60.50% [52.82, 68.04] | 66.5% / 58.5% | 1.007 / 0.864 | 6.70 / 4.31× | 8 / 82 |
| **TaiFoldHT ($K_c = 40$, cofactor-aware)** | 72.00% [65.17, 78.97] | **62.00%** [54.50, 69.31] | 66.5% / 57.0% | 1.108 / 0.857 | 6.34 / 4.51× | 13 / 96 |
| **TaiFoldHT ($K_c = 48$, default)** | **70.50%** [63.35, 77.44] | **61.00%** [53.65, 68.60] | 64.0% / 55.0% | 1.069 / 0.857 | **5.94 / 4.74**× | 13 / 90 |
| **TaiFoldHT ($K_c = 48$, protein-only)** | 70.50% [63.68, 77.23] | 60.50% [53.03, 68.27] | 67.0% / 56.0% | 1.020 / 0.856 | 6.06 / 4.67× | 19 / 104 |
| **TaiFoldHT ($K_c = 52$, cofactor-aware)** | 69.00% [61.76, 76.10] | 59.00% [51.04, 66.67] | 64.0% / 54.5% | 1.069 / 0.851 | 5.77 / 4.89× | 18 / 115 |
| **TaiFoldHT ($K_c = 56$, cofactor-aware)** | 67.00% [59.78, 74.40] | 56.00% [48.04, 63.68] | 62.0% / 51.0% | 1.118 / 0.840 | 5.59 / 5.09× | 25 / 98 |
| **TaiFoldHT ($K_c = 60$, cofactor-aware)** | 66.50% [58.85, 74.04] | 56.00% [47.72, 63.78] | 59.5% / 50.5% | 1.216 / 0.834 | 5.42 / 5.25× | 26 / 98 |
| **30 steps ($K_c = 48, c = 3, S_{\text{diff}} = 30$)** | 69.50% [62.05, 76.47] | 60.00% [52.02, 67.68] | 65.0% / 55.5% | 1.070 / 0.864 | 6.93 / 4.08× | 12 / 85 |
| **1 cycle ($K_c = 48, c = 1, S_{\text{diff}} = 20$)** | 70.00% [62.75, 76.92] | 58.50% [50.52, 66.03] | 64.5% / 54.0% | 1.201 / 0.843 | 4.06 / 6.99× | 15 / 90 |
| **Rigid freeze ($K_c = 48$, rigid apo)** | 69.00% [61.69, 76.02] | **37.00%** [29.25, 44.44] | 63.0% / 31.5% | 1.113 / 0.774 | 5.95 / 4.71× | **185 / 473** |

- **Metal/cofactor subset ($n = 119$, cofactor-aware vs. protein-only)**: Cofactor-aware caching improves Best-5 $< 2$ Å / Joint Any from 68.07% / 57.14% to **73.11% / 62.18%** (+5.04 pp each) at $K_c = 32$, from 70.59% / 59.66% to **71.43% / 63.03%** (+3.36 pp Joint) at $K_c = 40$, and raises Joint from 62.18% to **63.03%** (median LDDT-PLI $0.8571 \rightarrow 0.8702$) at $K_c = 48$.

- **Induced-fit receptor plasticity strata (Joint Any, Boltz-2 / TaiFoldHT / Rigid freeze)**: apo $C\alpha$ RMSD $\leq 1.25$ Å ($n = 47$): 85.1% / **72.3%** / 59.6%; 1.25–2.0 Å ($n = 93$): 71.0% / **62.4%** / 36.6%; $> 2.0$ Å ($n = 60$): 58.3% / **50.0%** / **20.0%**.

- **32-complex $u/c$ convergence**: As target warmup advances $u = 0 \rightarrow 1 \rightarrow 2 \rightarrow 3$, layer-48 pair tensor relative $L_2$ error vs. $u = 3$ drops monotonically ($0.3002 \rightarrow 0.1254 \rightarrow 0.0688 \rightarrow 0.0$; cosine $0.9649 \rightarrow 0.9957 \rightarrow 1.0000 \rightarrow 1.0000$). Extending candidate cycles beyond $c = 3$ ($c \in \{3, 4, 8, 16\}$) yields 68.75%, 62.50%, 65.62%, and 65.62% $< 2$ Å (59.38% peak Joint at $c = 3$, speedup dropping $4.78\times \rightarrow 1.54\times$).

#### Supplementary Table 2 | Zero-overhead cross-recycle boundary residual compensation (`res_carry`) and diffusion schedule ablation on FoldBench

Evaluated independently across all $n = 200$ FoldBench complexes (142 clusters; 119 fixed-cofactor + 81 pure-protein) at $K_c = 48, c = 3, S_{\text{diff}} = 20$ (except $S_{\text{diff}} = 24$ in the final arm) without modifying default Main Fig. 1–5 baselines. Round 1 pairs cross-cycle residual carry (`res_carry`) with reduced diffusion step scale (1.0 vs. 1.5), tighter initial noise scale ($g_0 = 0.4$ vs. 0.8), and 5-step post-diffusion geometric relaxation (+relax); Round 2 probes annealed front-loose/back-tight step-scale schedules. OST (%) reports the percentage of poses passing OpenStructure evaluation without parsing or geometry errors; paired $\Delta$ CIs and Win/Loss counts (W/L) are measured against default TaiFoldHT.

| Ablation Arm | Step / $g_0$ / `res_carry` | Best-5 $< 2$ Å [95% CI] | Joint Any [95% CI] | Top-1 $< 2$ Å / Joint | Clash ($< 0.9/< 1.5$) / OST | Warm E2E (s) | $\Delta< 2$ Å / $\Delta$Joint vs. Base (W/L) |
| --- | --- | --- | --- | --- | --- | --- | --- |
| **Baseline (default TaiFoldHT)** | 1.5 const / 0.8 / 0.0 | 70.50% [63.35, 77.44] | 61.00% [53.65, 68.60] | 64.0% / 55.0% | 13 / 90 (93.9%) | 5.940 | — |
| **Step 1.0** | 1.0 const / 0.8 / 0.0 | 72.50% [65.50, 78.97] | 59.50% [51.81, 67.34] | 65.5% / 50.5% | 56 / 215 (79.1%) | 5.952 | +2.00 pp (+8/−4) / −1.50 pp (+6/−9) |
| **Step 1.0, noise 0.4** | 1.0 const / 0.4 / 0.0 | 73.50% [66.83, 79.90] | 59.50% [52.31, 66.82] | 65.0% / 50.5% | 50 / 201 (81.2%) | 5.936 | +3.00 pp (+8/−2) / −1.50 pp (+6/−9) |
| **Residual carry** | 1.5 const / 0.8 / **1.0** | **72.00%** [64.82, 78.65] | **61.50%** [54.04, 68.95] | **66.0% / 56.0%** | **13 / 81 (94.3%)** | **5.924** | **+1.50 pp (+3/−0)** / +0.50 pp (+5/−4) |
| **Step 1.0, noise 0.4 + carry** | 1.0 const / 0.4 / **1.0** | **74.00%** [67.33, 80.31] | 60.50% [52.91, 67.90] | 65.0% / 51.0% | 48 / 192 (80.4%) | 5.920 | **+3.50 pp (+8/−1)** / −0.50 pp (+7/−8) |
| **Step 1.0, noise 0.4 + carry + relax** | 1.0 / 0.4 / 1.0 (+relax) | 73.00% [66.15, 79.51] | 57.00% [49.45, 64.95] | 65.0% / 46.5% | 38 / 173 (75.6%) | 7.007 | +2.50 pp (+7/−2) / −4.00 pp (+7/−15) |
| **Noise 0.4 + carry** | 1.5 const / **0.4** / **1.0** | 70.00% [62.83, 77.00] | **63.50%** [55.96, 70.94] | **66.0% / 56.0%** | **9 / 73 (93.9%)** | **5.923** | −0.50 pp (+3/−4) / **+2.50 pp (+7/−2)** |
| **Annealed half + carry** | 1.0→1.5→1.0 / 0.4 / 1.0 | 70.50% [63.26, 77.39] | 60.50% [52.69, 68.12] | 66.0% / 56.0% | 9 / 83 (94.1%) | 5.939 | +0.00 pp (+4/−4) / −0.50 pp (+5/−6) |
| **Annealed ramp + carry** | 1.0→1.8→1.0 / 0.4 / 1.0 | 70.50% [63.21, 77.55] | 61.00% [53.44, 68.50] | 66.0% / 54.0% | 14 / 76 (95.1%) | 5.926 | +0.00 pp (+3/−3) / +0.00 pp (+6/−6) |
| **Annealed ramp (24 steps) + carry** | ramp ($S_{\text{diff}} = 24$) / 0.4 / 1.0 | 70.00% [62.93, 77.23] | 60.50% [52.85, 67.95] | 65.5% / 56.5% | 16 / 84 (95.7%) | 6.335 | −0.50 pp (+3/−4) / −0.50 pp (+4/−5) |

#### Supplementary Table 3 | Runs N’ Poses ($n = 353$) similarity-bin and stoichiometry stratification

All 353/353 complexes (5,295 poses, 100.00% OST evaluation, 0 NaNs) compare warm BF16 Pairformer / FP32 diffusion Boltz-2 ($c = 4, S_{\text{diff}} = 200$) against standard TaiFoldHT ($K_c = 48, c = 3$ and $c = 2, S_{\text{diff}} = 20$, zero receptor freeze, zero post-cache full-stack cycles; speedups denote paired per-complex medians). High-similarity 90%–100% reaches 100.0%/100.0% with median L-RMSD 0.34 Å ($c = 3$) and 0.33 Å ($c = 2$).

| Cohort / Similarity Bin ($n$) | Boltz-2 $< 2$ Å / Joint | TaiFoldHT ($c = 3$) $< 2$ Å / Joint | TaiFoldHT ($c = 2$) $< 2$ Å / Joint | Med L-RMSD (Å) (B2 / c3 / c2) | Med LDDT-PLI (B2 / c3 / c2) | Speedup (c3 / c2) |
| --- | --- | --- | --- | --- | --- | --- |
| **All RNP (353)** | 75.07% / 73.37% | **69.97% / 67.71%** | 69.12% / 67.14% | 0.854 / 1.065 / 1.084 | 0.950 / 0.940 / 0.939 | **4.70**× **/ 5.61**× |
| **Multi-chain ($> 1$ protein chain; 31)** | 67.74% / **61.29%** | 64.52% / **61.29%** | 64.52% / 58.06% | 0.924 / 0.965 / 0.977 | — | 4.47× / 5.36× |
| **Multi-ligand ($> 1$ ligand/cofactor; 125)** | 80.00% / 78.40% | **77.60% / 75.20%** | 74.40% / 72.00% | 0.675 / 0.808 / 0.834 | — | 4.60× / 5.51× |
| **0%–60% Low-Similarity Aggregate (173)** | 59.0% / 56.6% | 52.6% / 50.3% | 50.9% / 49.1% | 1.49 / 1.89 / 1.96 | 0.932 / 0.919 / 0.917 | — |
| **0%–30% Pooled (24)** | 37.5% / 37.5% | 33.3% / 33.3% | 29.2% / 29.2% | 3.37 / 4.77 / 4.25 | 0.889 / 0.873 / 0.870 | — |
| **0%–20% (6)** | 16.7% / 16.7% | 16.7% / 16.7% | 16.7% / 16.7% | 7.69 / 7.20 / 7.81 | 0.775 / 0.782 / 0.778 | — |
| **20%–30% (18)** | 44.4% / 44.4% | 38.9% / 38.9% | 33.3% / 33.3% | 2.70 / 2.95 / 2.95 | 0.898 / 0.886 / 0.886 | — |
| **30%–40% (39)** | 53.8% / 53.8% | 41.0% / 41.0% | 35.9% / 35.9% | 1.90 / 2.77 / 3.69 | 0.926 / 0.916 / 0.912 | — |
| **40%–50% (51)** | 58.8% / 54.9% | 58.8% / 54.9% | 58.8% / 56.9% | 1.48 / 1.43 / 1.63 | 0.915 / 0.905 / 0.910 | — |
| **50%–60% (59)** | 71.2% / 67.8% | 62.7% / 59.3% | 62.7% / 59.3% | 0.88 / 1.03 / 1.12 | 0.951 / 0.942 / 0.941 | — |
| **60%–70% (57)** | 78.9% / 77.2% | **80.7%** / 75.4% | 78.9% / 75.4% | 0.98 / 1.14 / 1.12 | 0.954 / 0.949 / 0.946 | — |
| **70%–80% (67)** | 92.5% / 92.5% | 85.1% / 83.6% | 85.1% / 83.6% | 0.49 / 0.75 / 0.80 | 0.953 / 0.944 / 0.941 | — |
| **80%–90% (37)** | 100.0% / 97.3% | 91.9% / 91.9% | 94.6% / 91.9% | 0.38 / 0.48 / 0.50 | 0.967 / 0.955 / 0.953 | — |
| **90%–100% (19)** | 100.0% / 100.0% | **100.0% / 100.0%** | **100.0% / 100.0%** | 0.27 / 0.34 / 0.33 | 0.978 / 0.961 / 0.958 | — |

#### Supplementary Table 4 | DEKOIS 2.0 full 79-target benchmark (TaiFoldHT-VS vs. baselines)

All 79 targets evaluated blindly using real ColabFold MSAs for both TaiFoldHT-VS ($K_c = 48$ for 78 targets $\leq$ 780 tokens; adaptive $K_c = 40$ for 841-token PI3K$\gamma$ at 66.08 GiB peak GPU VRAM [67.55 GiB recorded CPU cache]; $c = 1$, $S_{\text{diff}} = 20$, $M = 1$ + Aff-0; 93,195 scored ligands + 5 RDKit conformer-skipped decoys; 22/93,195 Pass-2 Auto-FP32 recoveries; 0 NaNs; median 6.37 s/ligand total) and TaiFold-vinaHT (93,157 scored ligands [3,157 actives, 90,000 decoys]; 43 exclusions comprising 37 shared docking conformer failures, 5 additional decoy conformer failures, and 1 FP32-nonfinite decoy; 15 Auto-FP32 recoveries; 0 NaNs in scores), while Boltz-2 (paired) and AutoDock Vina share the 93,163-ligand docking-ready intersection (3,157 actives, 90,006 decoys; 37 conformer-preparation failures). Cross-method comparisons pair all 79 targets via 10,000-replicate bootstrap CIs and two-sided Wilcoxon signed-rank tests.

| Method | ROC AUC (Mean / Med) | PR AUC (Mean / Med) | BEDROC ($\alpha = 80.5$) | EF 0.5% (Mean / Med) | EF 1% (Mean / Med) | EF 5% (Mean / Med) |
| --- | --- | --- | --- | --- | --- | --- |
| **Boltz-2 (paired)** | 0.9105 / 0.9640 | 0.6843 / 0.7588 | 0.7756 / 0.8768 | 25.86 / 29.93 | 24.95 / 28.45 | 14.14 / 15.90 |
| **TaiFoldHT-VS** | **0.9012 / 0.9567** | **0.6591 / 0.7611** | **0.7489 / 0.8756** | **24.90 / 29.90** | **24.01 / 28.11** | **13.67 / 15.90** |
| **TaiFold-vinaHT** | 0.8969 / 0.9472 | 0.6236 / 0.7282 | 0.7227 / 0.8561 | 24.47 / 29.55 | 23.34 / 27.85 | 12.90 / 14.80 |
| **AutoDock Vina** | 0.6104 / 0.6053 | 0.0930 / 0.0608 | 0.1360 / 0.0971 | 4.58 / 4.30 | 4.06 / 2.38 | 2.64 / 1.99 |

- **Paired differences (TaiFoldHT-VS − Baseline, $n = 79$)**: vs. Boltz-2 (paired): $\Delta$ROC AUC = $-0.0093$ [$-0.0183$, $-0.0025$] ($P = 1.05 \times 10^{-2}$), $\Delta$PR AUC = $-0.0252$ ($P = 9.72 \times 10^{-5}$), $\Delta$BEDROC = $-0.0267$ [$-0.0489$, $-0.0091$] ($P = 1.63 \times 10^{-3}$), $\Delta$EF 1% = $-0.940$ [$-1.867$, $-0.233$] ($P = 0.0603$, 42/79 exact zero-difference ties); vs. TaiFold-vinaHT (exact 93,157-ligand paired intersection): $\Delta$ROC AUC = $+0.0043$ (0.9012 vs. 0.8969, **53/79 wins**, $P = 1.96 \times 10^{-3}$), $\Delta$PR AUC = $+0.0354$ (0.6590 vs. 0.6236, **56/79 wins**, $P = 1.06 \times 10^{-5}$), $\Delta$BEDROC = $+0.0261$ (0.7488 vs. 0.7227, **52/79 wins**, $P = 5.32 \times 10^{-4}$); vs. AutoDock Vina: $\Delta$ROC AUC = $+0.2908$ (**74/79 wins**, $P = 4.09 \times 10^{-13}$). Clean-MSA TaiFold-vinaHT vs. AutoDock Vina: $\Delta$ROC AUC = $+0.2865$ (**73/79 wins**, $P = 2.13 \times 10^{-13}$).

#### Supplementary Table 5 | MF-PCBA seven-assay full-library benchmark (349,716 candidates, 4,003 actives)

Blind TaiFoldHT-VS evaluated all 349,716/349,716 ligands with zero conformer skips, zero NaNs (52/349,716 = 0.0149% Auto-FP32 recoveries), identical fixed-rank and expected enrichment factors, and macro first place in AP and BEDROC ($\alpha = 20$). AID 743445 was excluded owing to a 37.789 Å docking-box offset and 49,995 zero-score ligands in the source docking benchmark.

| Model | AP | ROC AUC | BEDROC ($\alpha = 80.5$) | BEDROC ($\alpha = 20$) | EF 0.5% | EF 1% | EF 2% | EF 10% |
| --- | --- | --- | --- | --- | --- | --- | --- | --- |
| **TaiFoldHT-VS** | **0.0934** | **0.7996** | 0.2072 | **0.3451** | 16.33 | 13.51 | **11.14** | **5.04** |
| **Boltz-2** | 0.0929 | **0.7996** | **0.2082** | 0.3374 | **17.18** | **13.73** | 10.77 | 4.93 |
| **TaiFold-vinaHT** | 0.0915 | 0.7987 | 0.2034 | 0.3361 | 15.68 | 13.71 | 10.55 | 4.94 |
| **Boltzina (published)** | 0.0630 | 0.7641 | 0.1562 | 0.2738 | 11.94 | 10.12 | 8.21 | 4.20 |
| **AutoDock Vina** | 0.0125 | 0.5243 | 0.0243 | 0.0667 | 1.46 | 1.49 | 1.27 | 1.20 |

- **Baseline scope, EF 5%, & statistical pairing**: Boltzina (published) reports the published seven-assay MF-PCBA reference. Expected EF 5% values are 7.40 (TaiFoldHT-VS), 7.33 (Boltz-2), 7.15 (TaiFold-vinaHT), 5.70 (Boltzina [published]), and 1.19 (AutoDock Vina). Across paired assay-level bootstrap replicates versus Boltz-2, 95% CIs for all pairwise metric differences cross zero, reflecting limited power across seven assays rather than formal equivalence (per-assay semi-log ROC curves in Supplementary Fig. 6).

#### Supplementary Table 6 | CASP16 blind binding affinity ($n = 140$) and controlled Pass-2 Aff-0 ablation

Blind TaiFoldHT-VS evaluates all 140 ligands (Chymase, target L1000, $n = 17$ at $K_c = 48$; Autotaxin, target L3000, $n = 123$ at 846 tokens, adaptive $K_c = 40$, restoring full 11-chain stoichiometry across 5 dual-copy ligands). Sample-weighted metrics across all five columns (including RMSE) denote the ligand-count-weighted average of per-target metrics, $(123\,M_{\mathrm{L3000}} + 17\,M_{\mathrm{L1000}})/140$. Directly pooled $n = 140$ Pearson $r$ reaches 0.5836 (vs. sample-weighted 0.5718). Controlled Pass-2 ablations (shared crystal-holo anchored Pass-1 except $K_c = 56/64$ for Cached + 200-step Pass-2) match Supplementary Fig. 4; note that blind TaiFoldHT-VS yields MAE = 1.177 (reported as 1.18 $\mathrm{kcal\,mol^{-1}}$ in Main Results), whereas holo-anchored Pass-2 ablation Cached + Aff-0 yields MAE = 1.171 (reported as 1.17 $\mathrm{kcal\,mol^{-1}}$ in Supplementary Fig. 4).

| Scope ($n$) | Method | Pearson $r$ [95% CI] | Spearman $\rho$ | Kendall $\tau_b$ | MAE ($\mathrm{kcal\,mol^{-1}}$) | RMSE ($\mathrm{kcal\,mol^{-1}}$) |
|---|---|---|---|---|---|---|
| **Sample-wt (140)** | **Boltz-2** | 0.581 [0.452, 0.681] | 0.567 | 0.400 | 1.147 [1.014, 1.288] | 1.409 |
| **Sample-wt (140)** | **TaiFoldHT-VS (blind)** | **0.572** [0.449, 0.669] | **0.553** | **0.381** | **1.177** [1.038, 1.325] | **1.457** |
| **Sample-wt (140)** | **TaiFold-vinaHT** | 0.577 [0.451, 0.671] | 0.545 | 0.380 | 1.201 [1.056, 1.348] | 1.489 |
| **Pass-2 Ablation (140)** | Cached + 200-step Pass-2 | 0.5566 | 0.5362 | 0.3787 | 1.1612 | 1.4594 |
| **Pass-2 Ablation (140)** | Cached + 8-step Pass-2 | 0.4560 | 0.4268 | 0.3058 | 1.9129 | 2.1629 |
| **Pass-2 Ablation (140)** | **Cached + Aff-0** | **0.5717** | **0.5556** | **0.3878** | **1.1713** | **1.4168** |
| **Autotaxin (123)** | Cached + 200-step Pass-2 | 0.5680 | 0.5635 | 0.3965 | 1.1355 | 1.4427 |
| **Autotaxin (123)** | Cached + 8-step Pass-2 | 0.4833 | 0.4755 | 0.3430 | 1.8142 | 2.0807 |
| **Autotaxin (123)** | **Cached + Aff-0** | **0.5879** | **0.5792** | **0.4028** | **1.1580** | **1.4016** |
| **Chymase (17)** | Cached + 200-step Pass-2 | 0.4745 | 0.3382 | 0.2500 | 1.3476 | 1.5800 |
| **Chymase (17)** | Cached + 8-step Pass-2 | 0.2587 | 0.0748 | 0.0369 | 2.6265 | 2.7578 |
| **Chymase (17)** | **Cached + Aff-0** | **0.4545** | **0.3848** | **0.2794** | **1.2674** | **1.5271** |

- **Bias-centered MAE (Supplementary Fig. 4b)**: Removing per-target mean prediction offset yields centered MAEs of **1.0053** (Boltz-2), **1.0120** (Cached + 200-step Pass-2), **1.0364** (Cached + 8-step Pass-2), and **1.0287 $\mathbf{kcal\,mol^{-1}}$** (Cached + Aff-0).

#### Supplementary Table 7 | Unified warm GPU scaling (205–734 tokens), $>$800-token memory wall, and 7VH8 steady-state parity

Resident benchmarks (6 targets) ran identically on an 80 GiB MTT S5000 GPU (BF16 Pairformer + FP32 diffusion and affinity; Boltz-2 3×8 length-matched ligands vs. 3×32 ligands for cached methods; 1,296/1,296 runs, 0 NaNs), reporting per-target median ligand runtimes, ratios of per-target medians, and amortization ligand count $N_{\mathrm{even}} = t_{\mathrm{record}}/(t_{\mathrm{Boltz-2}} - t_{\mathrm{HT-VS}})$. Matched-8 sensitivity gives identical TaiFoldHT-VS speedups (9.27–9.96×). The memory-wall benchmark evaluates Autotaxin (target L3000, 846 tok) and PubChem AID 743445 (1,365 tok) structure co-folding (vs. structure-only Boltz-2 at 103.92 s and 323.73 s) alongside end-to-end TaiFold-vinaHT (reporting task-matched speedups versus full end-to-end Boltz-2 including 200-step affinity at 176.94 s and 400.27 s).

| Target (Tokens) | Boltz-2 (s/lig) | TaiFoldHT-VS (s/lig) | HT-VS Speedup [95% CI] | HT-VS PF Speedup | TaiFold-vinaHT (s/lig / Speedup) | Cache (HT-VS / vHT; or $K_c = 40/48$) | $N_{\mathrm{even}}$ (HT-VS) |
|---|---|---|---|---|---|---|---|
| 485317 (205, res) | 61.29 | **6.15** | **9.96**× [9.73, 10.17] | 3.73× | 16.63 / 3.68× | 4.84 GiB / 20.8 MiB | 0.27 lig |
| 493091 (261, res) | 63.49 | **6.43** | **9.87**× [9.73, 10.15] | 5.31× | 16.62 / 3.82× | 7.83 GiB / 33.7 MiB | 0.34 lig |
| 2097 (433, res) | 74.74 | **7.55** | **9.90**× [9.67, 10.12] | 9.22× | 13.95 / 5.36× | 21.52 GiB / 92.2 MiB | 0.64 lig |
| 588549 (580, res) | 95.91 | **9.87** | **9.71**× [9.42, 9.97] | 11.01× | 17.02 / 5.63× | 38.58 GiB / 165.1 MiB | 0.83 lig |
| 8DZ2 (612, res) | 100.97 | **10.32** | **9.78**× [9.47, 9.99] | 11.64× | 13.47 / 7.50× | 42.95 GiB / 183.8 MiB | 0.86 lig |
| 9FHK (734, res) | 124.41 | **13.30** | **9.36**× [8.88, 9.66] | **11.79**× | 13.75 / 9.05× | 61.76 GiB / 264.2 MiB | 1.04 lig |
| Autotaxin (846, struct) | 103.92 (176.94 E2E) | **34.99** ($K_c$=40 res) / 182.43 ($K_c$=48 CPU offload) | **2.97**× ($c = 2$: **4.18**×) / 0.57× | — | 16.85 E2E / **10.50**× (vs. E2E) | 68.35 / 82.02 GiB; vHT 0.34 GiB | — |
| AID 743445 (1,365, struct) | 323.73 (400.27 E2E) | 445.63 ($K_c$=40 CPU offload) / 513.36 ($K_c$=48 CPU offload) | 0.73× / 0.63× | — | **17.26 E2E** / **23.19**× (vs. E2E) | 177.85 / 213.42 GiB; vHT 0.89 GiB | — |

- **7VH8 homodimer steady-state (32 ZINC20 speed ligands; 6 arms × 5 = 30 nirmatrelvir poses)**: With templates:

TaiFoldHT ($K_c = 48, c = 3, S_{\text{diff}} = 20$) achieves best-of-5 L-RMSD 0.489 Å, LDDT-PLI 0.956 (Boltz-2 0.477 Å / 0.968), dimer C$\alpha$ RMSD 0.485 Å, and 3.57× speedup (14.56 vs. 51.97 s; 4.91× at $c = 2$; 2.87–3.60× with Aff-0). Without templates: 0.509 Å / 0.951, dimer C$\alpha$ RMSD 0.498 Å, ipTM 0.984, 3.66–5.02× speedup, zero homodimer collapse across all 30 poses.

#### Supplementary Table 8 | Direct cross-model warm transfer and reduced-step net cache factorization ($n = 200$, 142 clusters)

All arms run in persistent BF16 Pairformer / strict FP32 diffusion warm workers (OpenFold3 FP32 reference also shown). Reported speedups denote paired per-complex medians (medians of per-complex runtime ratios rather than ratios of cohort medians). Reduced-step uncached controls (Full $S_{\text{diff}} = 20/50$) factorize total speedup into step/cycle reduction and target-caching gains; length strata demonstrate monotonic net Pairformer and E2E scaling across all three architectures.

| Model | Arm ($c, S_{\text{diff}}$) | Best-5 $< 2$ Å [95% CI] | Joint Any [95% CI] | Top-1 $< 2$ Å / Joint | Med E2E (s) / PF (s) | Speedup vs. BF16 Full | Net Cache vs. Control (E2E / PF) |
|---|---|---|---|---|---|---|---|
| **Boltz-2** | Full ($c = 4, S_{\text{diff}} = 200$) | 76.00% [69.27, 82.14] | 70.50% [63.13, 77.17] | 72.5% / 66.5% | 29.44 / 6.33 | 1.00× | — |
| **Boltz-2** | Control ($c = 4, S_{\text{diff}} = 20$) | 75.00% [68.09, 81.55] | 67.50% [60.00, 74.74] | 71.0% / 62.5% | 10.12 / 6.26 | 2.86× | 1.00× / 1.00× |
| **TaiFoldHT** | 48/64 ($c = 3, S_{\text{diff}} = 20$, cofactor) | 70.50% [63.35, 77.44] | 61.00% [53.65, 68.60] | 64.0% / 55.0% | 5.94 / 2.32 | **4.74**× | **1.72**× **/ 2.70**× |
| **Protenix** | Full ($c = 10, S_{\text{diff}} = 200$) | 76.00% [69.35, 82.38] | 68.50% [61.41, 75.12] | 71.0% / 62.0% | 34.63 / 12.25 | 1.00× | — |
| **Protenix** | Matched ($c = 3, S_{\text{diff}} = 20$) | 72.00% [64.80, 78.71] | 64.50% [57.00, 71.36] | 67.0% / 59.5% | 7.39 / 3.71 | 4.67× | 1.00× / 1.00× |
| **ProtenixHT** | 40/48 ($c = 3, S_{\text{diff}} = 20$) | 70.00% [62.18, 76.89] | 57.50% [49.46, 65.10] | 63.5% / 51.5% | 5.91 / 2.04 | **5.82**× | **1.26**× **/ 1.82**× |
| **OpenFold3** | Full FP32 ($c = 4, S_{\text{diff}} = 200$) | 70.50% [63.32, 77.18] | 60.50% [52.97, 67.35] | 64.0% / 54.5% | 32.76 / 6.84 | 0.75× | — |
| **OpenFold3** | Full BF16 ($c = 4, S_{\text{diff}} = 200$) | 71.00% [63.64, 77.72] | 60.50% [52.97, 67.36] | 64.5% / 55.0% | 23.99 / 3.22 | 1.00× | — |
| **OpenFold3** | Matched ($c = 1, S_{\text{diff}} = 50$) | 68.50% [60.94, 75.62] | 54.50% [46.38, 62.14] | 58.5% / 44.5% | 6.71 / 0.80 | 3.56× | 1.00× / 1.00× |
| **OpenFold3HT** | 40/48 ($c = 1, S_{\text{diff}} = 50$) | 66.00% [58.46, 73.10] | 55.50% [47.22, 63.24] | 59.0% / **48.5%** | 6.96 / 0.66 | **3.54**× | 0.99× / **1.23**× |

- **Cycle-count convention**: ProtenixHT ($c = 3$ vs. 3) and OpenFold3HT ($c = 1$ vs. 1) compare at exact matched Pairformer cycle counts, whereas the Boltz-2 20-step control runs default four-pass recycling ($c = 4$ vs. 3 in TaiFoldHT); accordingly, TaiFoldHT’s 1.72× E2E and 2.70× Pairformer gains over that control reflect both target caching (~2.02× per-cycle Pairformer speedup) and the $4 \rightarrow 3$ cycle reduction.
- **Length-stratified net caching speedup (HT / Matched Uncached, E2E / Pairformer)**: For $P < 250$ ($n = 42$): OpenFold3HT 0.92× / 0.71×, ProtenixHT 0.99× / 0.94×; $250 \leq P < 400$ ($n = 117$): OpenFold3HT 0.99× / 1.24×, ProtenixHT 1.27× / 1.82×; $P \geq 400$ ($n = 41$): OpenFold3HT **1.10**× **/ 2.23**×, ProtenixHT **1.46**× **/ 2.44**×.
- **OpenStructure valid pose coverage and sensitivity**: Valid OpenStructure pose counts across the 1,000 generated samples (200 complexes × 5 draws) were 977 / 978 / 966 / 955 for OpenFold3 (Full FP32 / Full BF16 / Matched / OpenFold3HT; 3/200 zero-pose systems in each arm conservatively counted as failures) and 975 / 948 / 921 for Protenix (Full / Matched / ProtenixHT; 3 / 3 / 5 zero-pose systems out of 200 conservatively counted as failures). All three covalent FAD entries (8CKQ, 8CM2, 8CLW) pass 100% across full and cached arms; excluding them leaves relative cross-model parity unchanged, and Boltz-2 protein-only caching yields 70.5% $< 2$ Å / 60.5% Joint (nearly identical to 70.5% / 61.0%).

#### Supplementary Table 9 | ZINC22 18-target Stage-2 vs. Stage-3 stratification (`model_0` and `best-valid-of-5`), dimer initialization fix, and controls

All 9,000 Top-500 candidates plus 18 crystal references (45,090 Stage-3 poses) completed with zero NaNs, zero pose errors, and 4/9,018 Auto-FP32 recoveries, yielding 900 shortlisted candidates across 691 unique Murcko scaffolds plus 11 acyclic molecules (Stage 2: 89,985 scored, 15 ETKDG skips, 17/90,003 Auto-FP32, zero NaNs). Stage 3 uses uniform denoising start fraction $t_0/T = 0.6$ across all 18/18 targets.

| Cohort ($n$ poses) | Stage-2 PB (500 / 50) | S3 `model_0` PB (500 / 50) | S3 `best-5` PB (500 / 50) | S3 Vol. clear (`m0 / best-5`) | S3 Contact Rec (`best-5`) | S3 Top-50 5-Gate | S2 $\cap$ S3 Top-50 |
|---|---|---|---|---|---|---|---|
| **All 18 Targets (9,000)** | 59.52% / 64.44% | 62.51% / 69.11% | **85.98% / 87.56%** | 97.59% / 98.31% | 0.619 (78.0% $\geq$50%) | 91.56% | 32.3 / 50 (64.6%) |
| **17 Unique (excl. dup WRN)** | 60.32% / 65.53% | 64.04% / 70.82% | **86.34% / 87.65%** | 97.46% / 98.22% | 0.622 (78.8% $\geq$50%) | 91.71% | 32.8 / 50 (65.6%) |
| **Single-Pocket 10 (5,000)** | 72.52% / 81.40% | 75.02% / 83.60% | **90.38% / 92.20%** | 99.92% / 99.96% | 0.738 (97.7% $\geq$50%) | 94.20% | 38.7 / 50 (77.4%) |
| **Multi-Pocket 8 (4,000)** | 43.27% / 43.25% | 46.88% / 51.00% | **80.47% / 81.75%** | 94.67% / 96.25% | 0.469 (53.5% $\geq$50%) | 88.25% | 24.3 / 50 (48.5%) |
| **Monomers 11 (5,500)** | 62.76% / 68.00% | 67.36% / 74.55% | **89.67% / 92.18%** | 99.85% / 99.95% | 0.674 (85.4% $\geq$50%) | 90.91% | 36.5 / 50 (73.0%) |
| **Dimers 7 (3,500)** | 54.43% / 58.86% | 54.89% / 60.57% | **80.17% / 80.29%** | 94.03% / 95.74% | 0.531 (66.5% $\geq$50%) | 92.57% | 25.7 / 50 (51.4%) |
| **Crystal Ref 18 (18)** | 55.56% (10/18) | 38.89% (7/18) | **61.11% (11/18)** | 94.44% / 94.44% | 0.806 (88.9% $\geq$50%) | — | — |

- **Statistical tests & deduplication notes**: Paired Wilcoxon Stage-3 `best-valid-of-5` vs. Stage 2 across 18 targets: Top-500 PB $P = 7.63 \times 10^{-6}$ ($W = 0$, 18/18 improved), Top-50 PB $P = 1.94 \times 10^{-4}$; deduplicating WRN (8PFO and 9S18 averaged) across 17 unique proteins gives exact two-sided Wilcoxon $P = 1.53 \times 10^{-5}$ ($W = 0$, 17/17 improved for both Top-500 and Top-50). Across Top-500 candidates, disjoint Single-10 vs. Multi-8 Mann–Whitney $U$ relaxes from $P = 0.00290$ (Stage 2) to $P = 0.3503$ ($U = 50.5$, Stage-3 `best-valid-of-5`; 17-protein deduplicated 10 vs. 7 MWU $P = 0.475$), whereas unfiltered `model_0` poses retain a difference ($P = 0.0129$). In the 17 Unique row, all metrics average the two WRN structures (8PFO and 9S18) prior to taking the 17-protein mean (versus pooling all 9,000 poses including both WRN structures, which gives 97.59% / 98.31% volume clearance and 0.619 [78.0% $\geq$50%] contact recall). Notable multi-pocket and missing-loop targets: 9RS0 recovers from Stage-2 0.000 contact recall ($t_0/T = 0.4$) at $t_0/T = 0.6$ to **0.503** (74.0% $\geq$50%, 39.6% Top-500 PB) on `model_0` and **0.486** (63.4% $\geq$50%, 72.4% Top-500 / 64.0% Top-50 PB) on `best-valid-of-5`; 9FHK reaches 37.4% Top-500 / 40.0% Top-50 PB (Vol. clear 71.0%, 0.518/0.630 `best-valid-of-5` contact recall on Top-500/Top-50); 8QE2 reaches 97.8%/100.0% PB; 9P45 reaches 98.6%/96.0% PB.

- **Dimer centroid-centering fix (4-dimer pilot, $n = 400$/arm)**: Blind 100-ligand pilot yielded C$\alpha$ RMSD 2.095 Å and contact recall 0.181 (24.3% $\geq$50%); unpatched unfrozen anchoring caused origin clashes (RMSD 2.927 Å, PB 16.0%); centroid centering plus same-chain nearest-stem placement reduced RMSD to **1.045 Å**, lifted $\geq$50% contact recall to **66.5%**, and restored 9HQF volume clearance (67% $\rightarrow$ 100%) and PB (5% $\rightarrow$ 47% in 100-ligand pilot, 63.6% in full Stage-2 Top-500, and 83.8% Top-500 / 86.0% Top-50 `best-valid-of-5` in Stage 3).

- **Internal negative controls & uncached parity (Supplementary Fig. 5)**: Across KRAS G12D (9P45, $n = 500$ vs. 100), TP53 Y220C (9S9O, $n = 500$ vs. 98 strictly disjoint controls after excluding overlapping `9S9O_U01770` and `9S9O_U01089`), and QPCT (9U64, $n = 500$ vs. 100), prioritized vs. lower-ranked negative-control probabilities (drawn from ranks 151–2,000 of a preliminary docking pool) show 2.07×, 2.06×, and 1.54× mean separation (2.03×, 2.19×, and 1.48× median separation; two-sided MWU $P = 5.94 \times 10^{-53}$, $5.80 \times 10^{-53}$, and $1.14 \times 10^{-51}$); blind uncached Boltz-2 parity ($n = 453$) yields $r_{\text{prob}} = 0.932$ / 0.788 / 0.792 (MAE 0.023 / 0.035 / 0.039) and $r_{\text{val}} = 0.959$ / 0.881 / 0.931 (MAE 0.090 / 0.202 / 0.118).

#### Supplementary Table 10 | Retrospective DEKOIS 2.0 depth-scaling validation

To test whether deeper shortlisted pools recover true experimentally validated actives rather than extreme-value tail artifacts, all 79 DEKOIS 2.0 targets were ranked by AutoDock Vina docking score and reranked within each shortlist depth (1.5% matching 150/10,000 to 100.0%, with target-level shortlist and top-$k$ counts rounded as $\lfloor d \cdot N \rfloor$ for depth fraction $d$ and target library size $N$) by clean-MSA TaiFold-vinaHT predicted binding probability; expanding the window from 1.5% to 5.0% (500/10,000 equivalent) nearly doubles top-1% active recall from 5.32% to 10.37% (+95% relative gain).

| AutoDock Vina Shortlist Depth | Vina Active Recall (%) | Reranked Top-1% Active Recall (%) | Reranked Top-5% Active Recall (%) |
| --- | --- | --- | --- |
| **1.5%** (150/10k equiv.) | 5.83% | **5.32%** | 5.83% |
| **5.0%** (500/10k equiv.) | 13.82% | **10.37%** (+95% rel.) | 13.82% |
| **10.0% / 20.0%** | 22.28% / 34.94% | **13.25% / 16.70%** | 20.19% / 29.09% |
| **50.0% / 100.0%** | 66.17% / 100.00% | **22.27% / 22.68%** | 49.60% / 64.89% |

#### Supplementary Table 11 | Canonical mode reproducibility specification and software stack

Summary of canonical inference configurations, precision guards, and software/hardware stack across all main and supplementary figures.

| Canonical Mode | Scope / Figures | Pairformer | Sampler / Affinity | Guard / NaN Audit |
| --- | --- | --- | --- | --- |
| **TaiFoldHT** | Figs. 1, 2, 4c–f, 5 (Stage 3) | $K_c = 48/64$ ($K_c = 40$ if $F > 780$), $c = 3$, BF16, cofactor-aware | $S_{\text{diff}} = 20$ FP32, $M = 5$; Stage 3 adds Aff-0 | 0 NaN (FoldBench, RNP, Stage 3 4/9,018 Auto-FP32) |
| **TaiFoldHT-VS** | Figs. 3, 4a–b | $K_c = 48/64$ ($40$ for PI3K$\gamma$/Autotaxin), $c = 1$, BF16 | $S_{\text{diff}} = 20$ FP32, $M = 1$, blind + Aff-0 | 22 DEKOIS + 52 MF-PCBA Auto-FP32; 0 NaN |
| **TaiFoldHT-VS (pocket-guided)** | Fig. 5 (Stage 2), Supplementary Fig. 5 | $K_c = 48/64$, $c = 1$, BF16, unfrozen, centroid-aligned | $S_{\text{diff}} = 20$, $M = 1$, $0.1\times$ noise + Aff-0 | 17/90,003 Auto-FP32; 0 NaN, 15 ETKDG skips |
| **ProtenixHT** | Fig. 4c–f | $K_c = 40/48$, $c = 3$, BF16 | $S_{\text{diff}} = 20$ FP32, $M = 5$, blind | 0 NaN ($n = 200$ FoldBench) |
| **OpenFold3HT** | Fig. 4c–f | $K_c = 40/48$, $c = 1$, BF16, diffusion-cond. cache, compact pair-projection storage | $S_{\text{diff}} = 50$ FP32, $M = 5$, blind | 0 NaN ($n = 200$ FoldBench) |
| **TaiFold-vinaHT** | Fig. 3, Fig. 4a–b, Supplementary Fig. 2 | Full Pairformer projection cropped to pocket, 6 passes | Vina 1.2.7 + Aff-0 FP32 affinity | 15 DEKOIS Auto-FP32, 0 NaNs in scores; low VRAM (2.8–4.4 GiB for $\leq 734$ tok; 5.4–5.6 GiB up to 1,365 tok) |

- **Software and MUSA GPU stack**: Boltz-2 v2.2.1, Protenix v2.0.0, OpenFold3 v0.4.5, PyTorch 2.9.1, PyTorch Lightning 2.5.0, AutoDock Vina 1.2.7, OpenStructure, UCSF ChimeraX 1.11.1, and RDKit 2026.3.3 executed on dedicated 80 GiB Moore Threads MTT S5000 MUSA GPUs.

#### Supplementary Table 12 | ZINC22 18-target screening cohort metadata and Fig. 5f representative candidates

Complete receptor metadata and Stage-3 Top-50 summary across all 18 co-crystal structures (17 unique proteins; Werner syndrome helicase WRN represented by PDB 8PFO and PDB 9S18), together with exact identifiers, SMILES strings, and physicochemical properties of the three representative Stage-3 candidates shown in Main Fig. 5f.

| Target | PDB ID | Area | Pocket Regime | Oligomer | S3 Top-50 Med (Ref.) | S3 Top-50 PB (`bv5`) | Unique Scaffolds |
|---|---|---|---|---|---|---|---|
| **SARS-CoV-2 Mpro** | 8DZ2 | Antiviral | Single-pocket | Dimer | 0.893 (0.999) | 90.0% | 37 |
| **ESR1** | 1SJ0 | Oncology | Single-pocket | Monomer | 0.818 (0.945) | 96.0% | 35 |
| **QPCT** | 9U64 | Immuno-onc. | Single-pocket | Monomer | 0.804 (0.841) | 100.0% | 44 |
| **TP53 Y220C** | 9S9O | Oncology | Single-pocket | Monomer | 0.761 (0.901) | 98.0% | 36 |
| **BRD9** | 9ZU3 | Epigenetic | Single-pocket | Dimer | 0.712 (0.681) | 100.0% | 44 |
| **PTPN2** | 9VRS | Immuno-onc. | Single-pocket | Monomer | 0.687 (0.943) | 94.0% | 36 |
| **PRMT5** | 9N3R | Epigenetic | Single-pocket | Monomer | 0.659 (0.353) | 88.0% | 40 |
| **MTHFD2** | 9IT3 | Oncology | Single-pocket | Monomer | 0.570 (0.743) | 98.0% | 36 |
| **TREX1** | 9O0X | Immuno-onc. | Single-pocket | Monomer | 0.541 (0.165) | 72.0% | 41 |
| **SARM1** | 9HQF | Neurodeg. | Single-pocket | Dimer | 0.498 (0.514) | 86.0% | 43 |
| **WRN (conformer 2)** | 9S18 | Oncology | Multi-pocket | Monomer | 0.635 (0.803) | 92.0% | 44 |
| **MAT2A** | 8QE2 | Oncology | Multi-pocket | Monomer | 0.584 (0.172) | 100.0% | 44 |
| **WRN (conformer 1)** | 8PFO | Oncology | Multi-pocket | Monomer | 0.575 (0.692) | 80.0% | 44 |
| **TEAD4** | 9SYN | Oncology | Multi-pocket | Dimer | 0.553 (0.651) | 94.0% | 41 |
| **METTL3/14** | 9RS0 | Epigenetic | Multi-pocket | Dimer | 0.478 (0.151) | 64.0% | 41 |
| **KRAS G12D** | 9P45 | Oncology | Multi-pocket | Monomer | 0.455 (0.946) | 96.0% | 37 |
| **Vaccinia F13** | 9FHK | Antiviral | Multi-pocket | Dimer | 0.445 (0.269) | 40.0% | 29 |
| **PYCR1** | 9P0T | Oncology | Multi-pocket | Dimer | 0.433 (0.636) | 88.0% | 44 |

| Target (PDB) | Candidate ID | Canonical SMILES | $\Delta G$ (kcal mol$^{-1}$) | Prob. | QED | SA | Tanimoto |
|---|---|---|---|---|---|---|---|
| **Mpro (8DZ2)** | `8DZ2_U02360` | `C[C@@H]1CCN(C(=O)[C@H]2C[C@@H](O)C2)C[C@@H]1NC(=O)Cn1cnccc1=O` | −7.9 | 0.967 | 0.75 | 3.39 | 0.147 |
| **ESR1 (1SJ0)** | `1SJ0_U03033` | `O=C(OC[C@H]1C[C@@H]1C(F)(F)F)C1(c2ccc(O)cc2)CC1` | −8.6 | 0.895 | 0.87 | 3.47 | 0.171 |
| **QPCT (9U64)** | `9U64_U00898` | `CCn1cncc1CNc1ccc2ncccc2c1` | −9.6 | 0.877 | 0.78 | 2.22 | 0.205 |

### Supplementary Figures

#### Supplementary Figure 1 | Full Runs N’ Poses similarity stratification (0%–100%) and stoichiometry breakdown

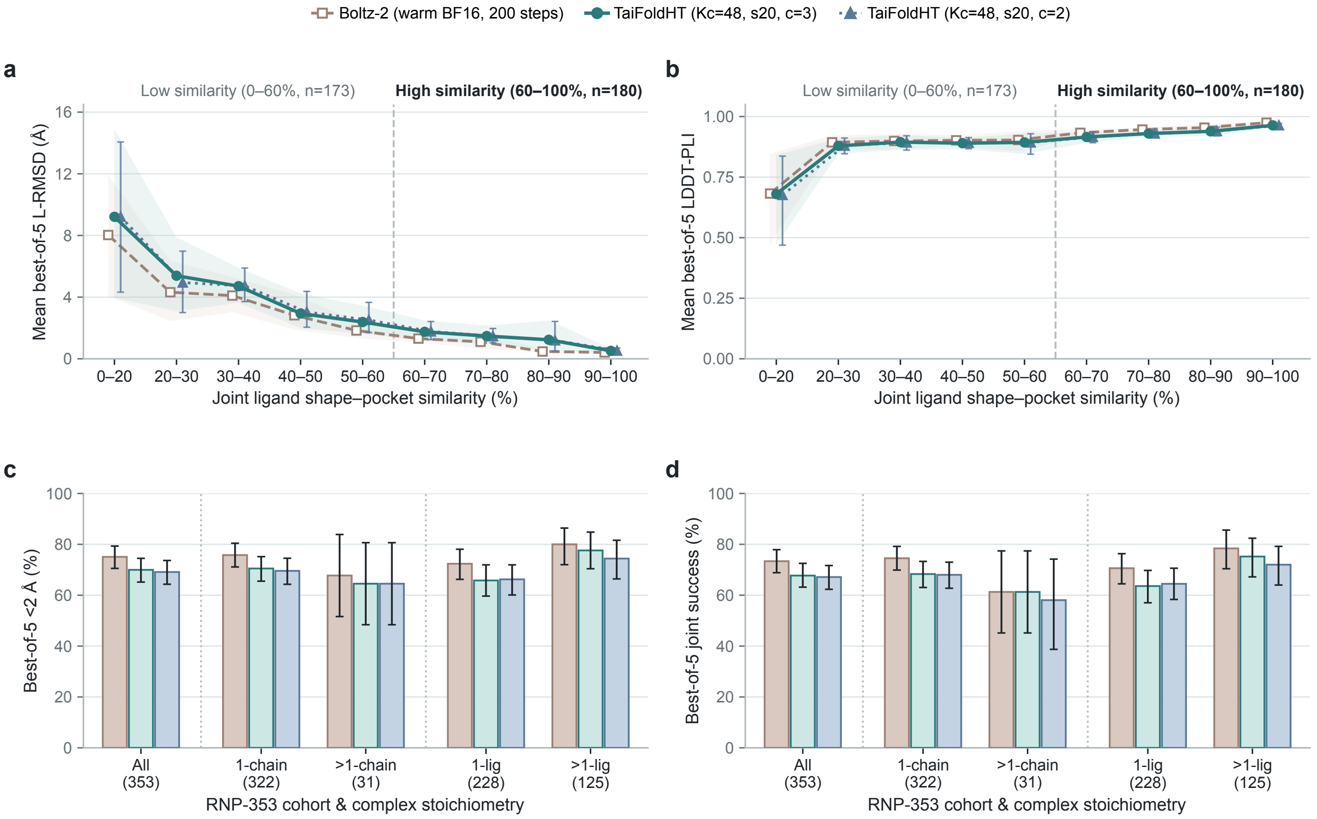



**a,b**, Mean best-of-5 L-RMSD (**a**) and LDDT-PLI (**b**) across all nine joint ligand–pocket similarity bins ($n = 353$ complexes; 100% OpenStructure coverage, five 20-step diffusion samples for cached arms vs. 200 steps for warm BF16 Boltz-2; corresponding bin medians are listed in Supplementary Table 3), showing full high-similarity recovery under standard $K_c = 48$ ($c = 3$ and $c = 2$) with 4.70–5.61-fold speedup. **c,d**, Stratification by receptor chain count (single-chain $n = 322$ vs. multi-chain $n = 31$) and ligand stoichiometry (single-ligand $n = 228$ vs. multi-ligand/cofactor $n = 125$). Error bars indicate 2,000-replicate bootstrap 95% CIs.

#### Supplementary Figure 2 | Beyond the 800-token GPU memory wall (Autotaxin and AID 743445)

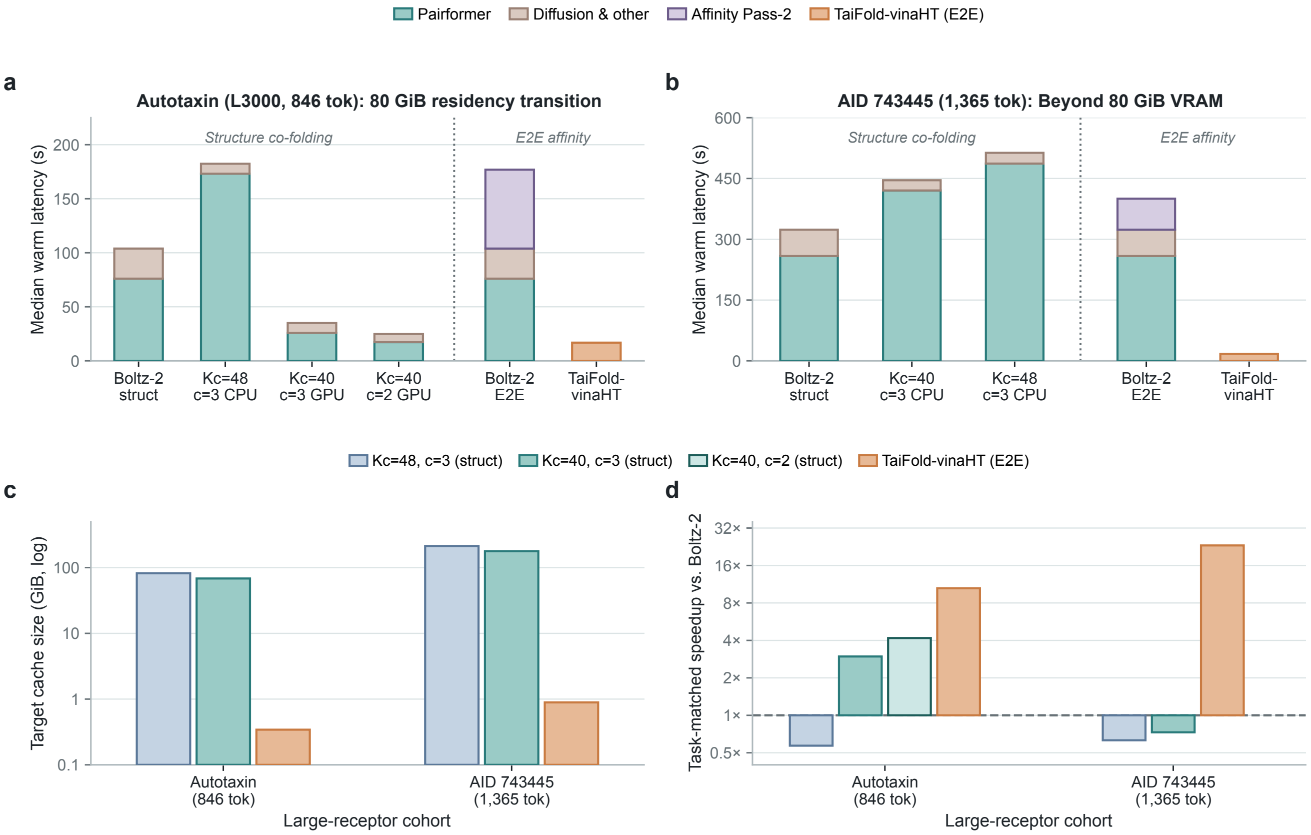



**a,b**, Median per-ligand warm latency on 846-token Autotaxin (target L3000, **a**) and 1,365-token AID 743445 (**b**), separated into structure co-folding (left of dotted divider) and end-to-end (E2E) affinity screening (right of dotted divider). For structure co-folding, host CPU memory offloading ($K_c = 48$ at 82.02 GiB on Autotaxin; 177.85 and 213.42 GiB on AID 743445) slows inference below structure-only Boltz-2 (103.92 s and 323.73 s) owing to repeated host-to-GPU transfers, whereas adaptive GPU-resident depth reduction ($K_c = 40$ at 68.35 GiB) restores 34.99 s ($c = 3$) and 24.84 s ($c = 2$) latency on Autotaxin. For E2E affinity screening, low-memory TaiFold-vinaHT maintains 16.85–17.26 s per-ligand latency versus 176.94 s and 400.27 s for full E2E Boltz-2 (including 200-step Pass-2 affinity diffusion). **c,d**, Target pair-cache footprints (**c**, including compact TaiFold-vinaHT caches of 0.34 GiB and 0.89 GiB; caches exceeding 80 GiB spill to host CPU memory) and task-matched speedups relative to warm Boltz-2 across all four arms (**d**): structure-caching arms compared against structure-only Boltz-2 (0.57×, 2.97×, and 4.18× on Autotaxin; 0.63× and 0.73× on AID 743445) and TaiFold-vinaHT compared against full E2E Boltz-2 (10.50× on Autotaxin and 23.19× on AID 743445; Supplementary Table 7).

### Supplementary Figure 3 | Rigid apo receptor freezing versus unfrozen few-step co-folding across three architectures

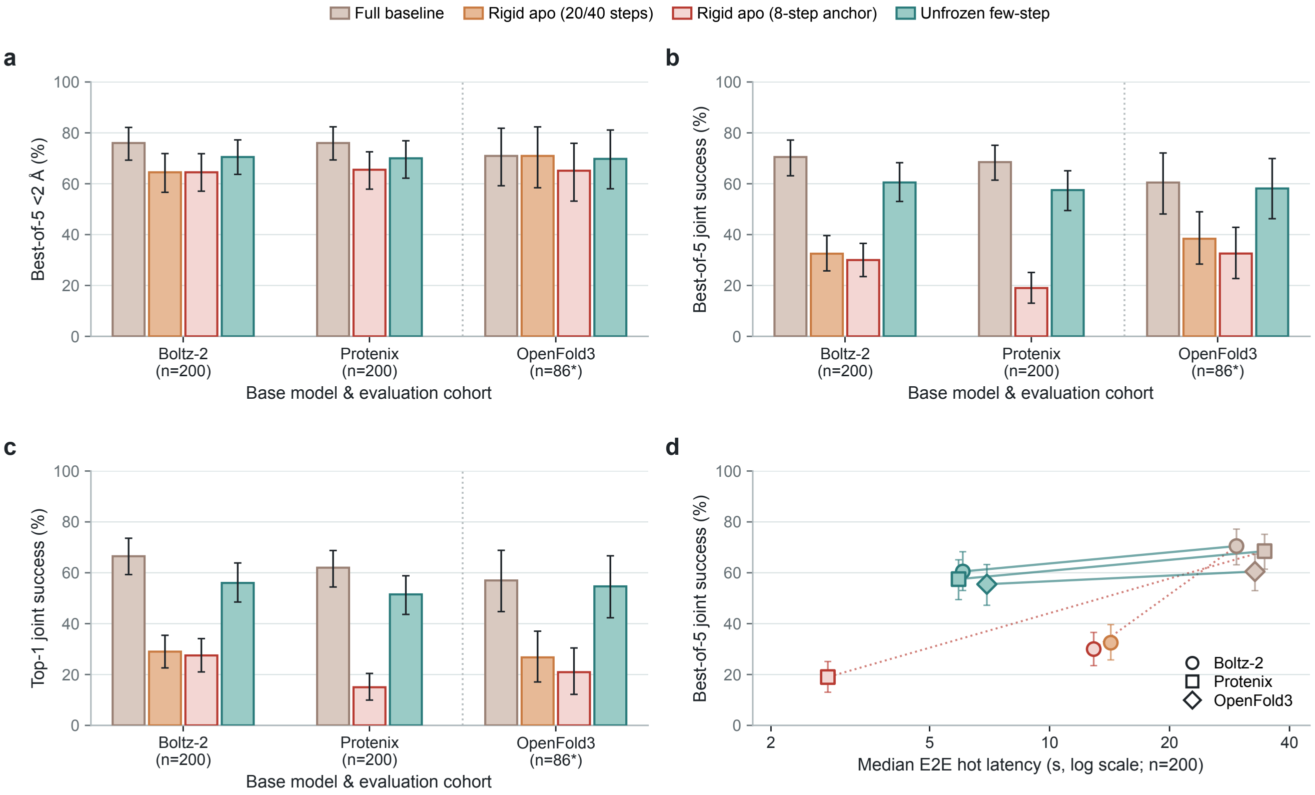



**a–c**, Rigid predicted-apo receptor freezing (Rigid apo [20/40 steps] and Rigid apo [8-step anchor]) versus unfrozen few-step cached co-folding (Unfrozen few-step) across Boltz-2 ($n = 200$; protein-only caching cohort across all three cached arms, reported as Best-5 $< 2$ Å / Joint Any [Top-1 Joint]: 64.5%/32.5% under 20-step rigid freezing, 64.5%/30.0% under 8-step rigid anchoring, and 70.5%/60.5% [Top-1 Joint 56.0%] at 6.06 s unfrozen, compared against cofactor-aware 70.5%/61.0% [Top-1 Joint 55.0%] at 5.94 s and 69.0%/37.0% rigid in Fig. 2b and Supplementary Table 1), Protenix ($n = 200$; evaluated under 8-step rigid anchoring at 65.5%/19.0% vs. 70.0%/57.5% unfrozen), and OpenFold3 ($n = 86*$, paired cold-worker ablation subset omitted from the $n = 200$ warm comparison). **d**, Joint-success versus median warm runtime (labeled E2E hot latency) Pareto frontier across $n = 200$ warm workers (primary configuration per arm; OpenFold3 full parent plotted at its FP32 baseline of 32.76 s alongside its $n = 200$ BF16 baseline of 23.99 s in Fig. 4e,f and Supplementary Table 8).

### Supplementary Figure 4 | Controlled Pass-2 affinity ablation: Aff-0 coordinate reuse versus 8-step truncated diffusion

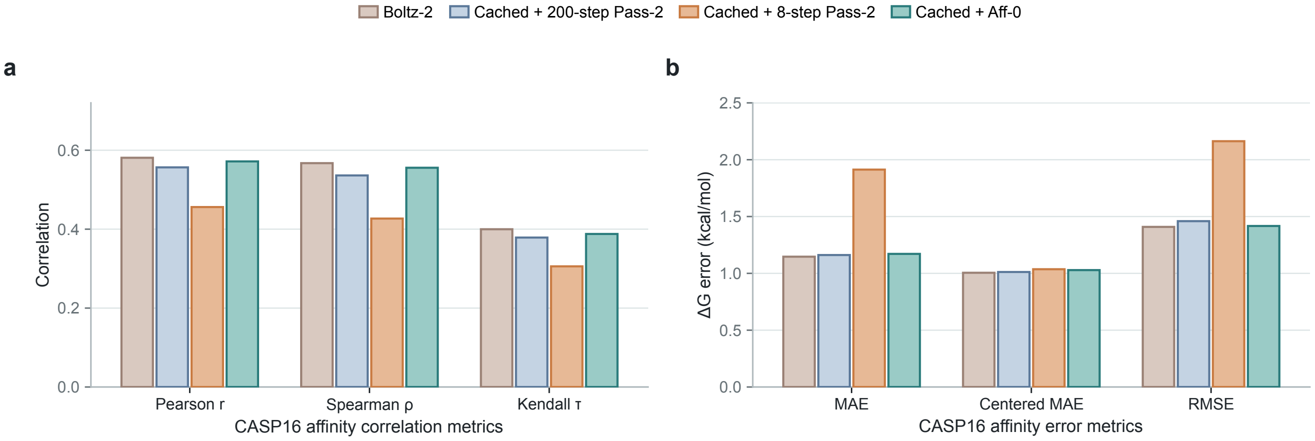


**a,b**, Controlled single-factor Pass-2 ablation on CASP16 ($n = 140$; Supplementary Table 6) comparing unmodified Boltz-2 (200-step Pass-2), Cached + 200-step Pass-2 ($K_c = 56/64$ baseline), Cached + 8-step Pass-2 (truncated pocket diffusion from shared holo-anchored Pass-1 coordinates), and Cached + Aff-0 (direct Pass-1 coordinate reuse without Pass-2 diffusion) on sample-weighted correlations (**a**) and $\Delta G$ prediction errors (**b**; Centered MAE denotes MAE after subtracting per-target mean bias). Truncating Pass-2 diffusion degrades calibration (MAE 1.91 kcal mol$^{-1}$, $r = 0.456$), whereas holo-anchored Cached + Aff-0 preserves full accuracy ($r = 0.572$, MAE 1.17 kcal mol$^{-1}$, Centered MAE 1.03 kcal mol$^{-1}$; blind TaiFoldHT-VS in Fig. 3c reaches MAE 1.18 kcal mol$^{-1}$).

### Supplementary Figure 5 | Stage-2 internal negative controls and uncached Boltz-2 parity in ZINC22 screening

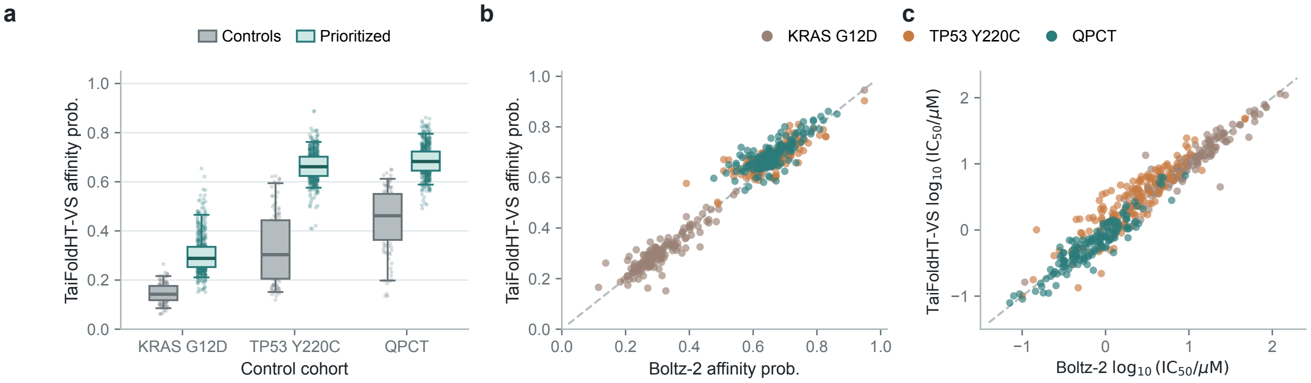


**a**, Pocket-guided Stage-2 TaiFoldHT-VS predicted binding probabilities comparing lower-ranked negative controls (drawn from ranks 151–2,000 of a preliminary docking pool) against prioritized candidate pools ($n = 500$/target) across KRAS G12D ($n = 100$ controls; 2.07-fold mean / 2.03-fold median, two-sided Mann–Whitney $U$ $P = 5.94 \times 10^{-53}$), TP53 Y220C ($n = 98$ strictly disjoint controls after excluding overlapping `9S9O_U01770` and `9S9O_U01089`; 2.06-fold mean / 2.19-fold median, $P = 5.80 \times 10^{-53}$), and QPCT ($n = 100$ controls; 1.54-fold mean / 1.48-fold median, $P = 1.14 \times 10^{-51}$; $n = 1,798$ total). **b,c**, Blind uncached Boltz-2 versus pocket-guided Stage-2 TaiFoldHT-VS parity across $n = 453$ paired ligands (150 candidates + 1 crystal reference per target) for binding probability (**b**; $r = 0.932$ / 0.788 / 0.792, MAE = 0.023 / 0.035 / 0.039) and continuous predicted affinity $y = \log_{10}(\mathrm{IC}_{50}/\mu\mathrm{M})$ (**c**; $r = 0.959$ / 0.881 / 0.931, MAE = 0.090 / 0.202 / 0.118).

### Supplementary Figure 6 | Per-assay semi-logarithmic ROC curves across seven MF-PCBA bioassays

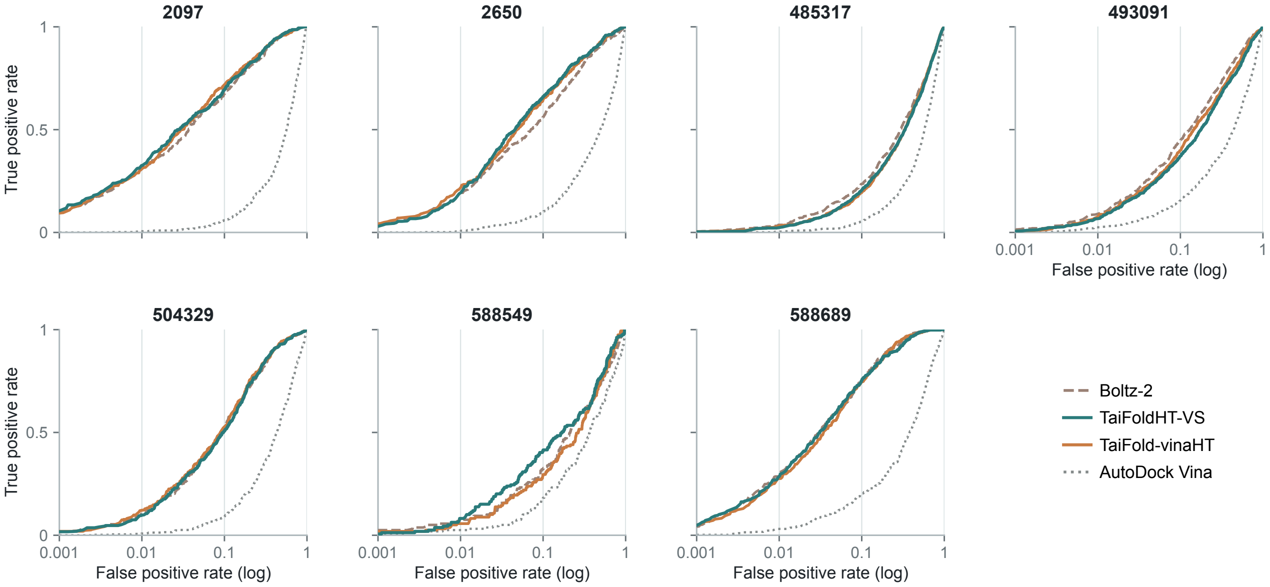


Individual semi-logarithmic ROC curves across all seven shared MF-PCBA bioassays (PubChem BioAssay AIDs 2097, 2650, 485317, 493091, 504329, 588549, and 588689; 349,716 compounds, 4,003 actives), comparing blind TaiFoldHT-VS against uncached Boltz-2, TaiFold-vinaHT, and AutoDock Vina (macro summary in Main Fig. 3b and Supplementary Table 5).
